# Distinct Blood Transcriptomic Modules Predict Injury Severity and Forelimb Recovery After Spinal Cord Injury

**DOI:** 10.64898/2026.12.04.771475

**Authors:** Jason H. Gumbel, Mayra Arellano, Amity Lin, Michelle Por, Cleopa Omondi, Abel Torres-Espín, J. Russell Huie, Michael C. Oldham, Adam R. Ferguson, Jacqueline C. Bresnahan, Michael S. Beattie, Nikos Kyritsis

## Abstract

The peripheral blood transcriptome reflects the systemic immune response to spinal cord injury (SCI), but whether it carries separable information about injury severity and functional recovery has not been tested under controlled conditions. We performed 3*′* tag RNA sequencing on white blood cells collected from Long-Evans rats at 6, 24, 48, and 72 hours after graded unilateral cervical contusion SCI or sham laminectomy and related the transcriptome to forelimb function over 6 weeks. Differential expression relative to sham controls was concentrated at 48 hours. Weighted gene co-expression network analysis identified two modules with distinct, phase-specific properties. A cytotoxic lymphocyte module enriched for natural killer cell chemotaxis, lymphocyte migration, and allograft rejection genes remained elevated through 48 hours after severe injury and discriminated severe from non-severe SCI at that time point. A neuro-immune module enriched for NGF-stimulated, AP-1–mediated transcription varied little across animals at 6 hours but at 48–72 hours predicted the extent of forelimb recovery from the early post-injury deficit. The two modules were uncorrelated. These findings indicate that a single blood sample collected 48 hours after injury provides distinct transcriptomic information about injury severity and prognosis, supporting blood transcriptomics as a platform for SCI biomarker development.

## Introduction

Inflammation is a defining feature of spinal cord injury (SCI) pathobiology, and its role in shaping outcomes has been debated for decades. The post-injury immune response has long been framed as predominantly destructive, a cascade of neutrophil infiltration, microglial activation, and proinflammatory cytokine release that amplifies the primary mechanical injury through excitotoxicity, oxidative stress, and immune-mediated demyelination (1–6). This view motivated clinical trials of broad anti-inflammatory agents, including methylprednisolone, whose marginal and contested benefits have left the field without an approved neuroprotective therapy (7, 8). A more nuanced picture has since emerged, in which inflammation after SCI is not uniformly detrimental and, in vertebrates that regenerate the central nervous system (CNS), is itself required for regeneration (9, 10). Macrophage- and microglia-mediated debris clearance and scar formation, neutrophil-derived neuroprotective signals, regulatory T cell activity, and the resolution phase of innate immunity all contribute to axonal sprouting, remyelination, and functional recovery (11–16). The critical variable is therefore not whether inflammation occurs but how it is regulated over time, including its magnitude, its cellular composition, and the transition to resolution (4, 17).

This phase-dependent biology has reframed the therapeutic challenge in SCI. The goal is not wholesale immunosuppression but timed immunomodulation that dampens early destructive activation while preserving and amplifying resolution signals (5, 17, 18). Such an approach requires a way to monitor the inflammatory state of individual patients in real time. In current clinical practice, however, the immune phase of any given patient is opaque. There are no validated blood biomarkers of inflammatory state and no means to determine whether a patient is in the acute proinflammatory phase, transitioning toward resolution, or already in the immunosuppressed state that characterizes SCI-induced immune deficiency syndrome (SCI-IDS) (19–24).

Peripheral blood represents a potentially powerful window into this dynamic. Circulating white blood cells (WBCs) undergo rapid and profound reorganization after SCI, reflecting both the local inflammatory environment of the spinal cord and the systemic immune response to CNS injury (21–23, 25). Transcriptomics of these cells captures this reorganization with high sensitivity and temporal resolution. In the Transforming Research and Clinical Knowledge in SCI (TRACK-SCI) study (26, 27), WBC transcriptomic signatures in human acute SCI predicted injury severity with an accuracy of 72.7% and an area under the receiver operating characteristic curve (AUC) of 0.87 for complete injuries, establishing proof of concept for WBC-derived blood RNA as a diagnostic biomarker (28). Human studies, however, face fundamental constraints. Injury severity is uncontrolled, sampling time is variable and often late relative to injury onset, longitudinal resolution is limited, surgical trauma controls are often absent, and functional and neurological outcomes are confounded by severity and location of injury, heterogeneity in biological response to injury, and treatment characteristics such as rehabilitation intensity. These limitations make it difficult to address the most critical questions for translational development. Does the WBC transcriptome differentiate between phases of the post-injury immune response? Are there phase-specific signatures that report on injury severity as distinct from eventual functional recovery? And could such signatures inform both biomarker development and the design of timed immunomodulatory interventions?

Here we address these questions using a controlled preclinical model of graded cervical contusion SCI in Long-Evans rats, with precisely timed longitudinal blood sampling at 6, 24, 48, and 72 hours post-injury (hpi), sham surgical controls, and 6-week behavioral outcome tracking. Using weighted gene co-expression network analysis (WGCNA), pathway enrichment characterization of modules, and diagnostic and prognostic modeling, we examine the temporal organization of the peripheral immune response and identify gene co-expression modules whose biological identities and clinical utility are phase-specific.

## Results

### Graded injury severity produces dose-dependent forelimb motor deficits

To characterize the peripheral blood transcriptomic response to cervical SCI, we performed 3*′* tag RNA sequencing on WBC RNA collected at four acute time points (6, 24, 48, and 72 hpi) from 36 Long-Evans rats subjected to unilateral cervical contusion at mild (75 kdyn), moderate (100 kdyn), or severe (150 kdyn) injury intensities (*n* = 12 per group, 6 males and 6 females), plus a sham surgical control group (laminectomy only, *n* = 6, sampled through 48 hpi; Figure 1). After quality control and normalization (Supplemental Figure 1), 132 acute samples from 42 animals and 9,764 expressed genes were available for differential expression analysis (see Methods).

**Figure 1.**
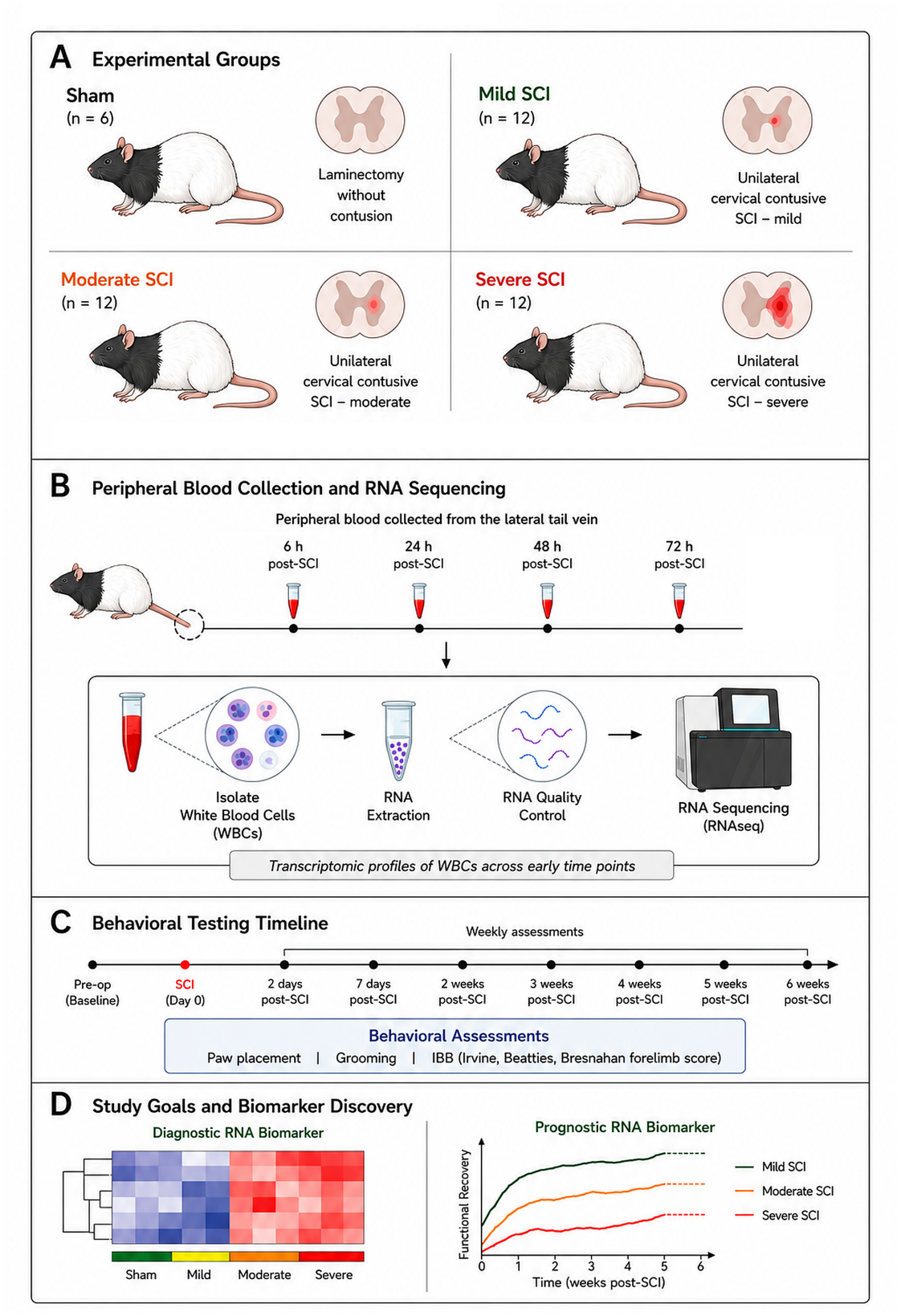
Study design and experimental overview. (**A**) Experimental groups: sham surgical controls (laminectomy without contusion, *n* = 6), mild SCI (75 kdyn, *n* = 12), moderate SCI (100 kdyn, *n* = 12), and severe SCI (150 kdyn, *n* = 12). All groups comprised equal numbers of male and female Long-Evans rats. Spinal cord cross-sections illustrate graded lesion severity at C5. (**B**) Peripheral blood collection and RNA sequencing pipeline. Blood was collected from the lateral tail vein at 6, 24, 48, and 72 hours post-injury (hpi). White blood cells (WBCs) were isolated, RNA was extracted and quality assessed, and 3^*′*^ tag RNA sequencing was performed. (**C**) Behavioral testing timeline. Three complementary forelimb tests, paw placement, grooming, and the Irvine, Beatties, and Bresnahan (IBB) forelimb scale, were administered at 2 and 7 days post-injury and then weekly to day 42. (**D**) Study goals and biomarker discovery framework. Two RNA biomarker targets were pursued: a diagnostic biomarker distinguishing injury severity from WBC gene expression at 48 hpi (left; heatmap schematic colored by severity group) and a prognostic biomarker predicting long-term functional recovery (right; schematic of severity-dependent recovery curves).

Forelimb motor function was assessed with three complementary tests applied preoperatively, at 2 and 7 days post-injury, and then weekly until 42 days. These were the Irvine, Beatties, and Bresnahan (IBB) forelimb scale (0–9, higher scores indicate better function) (29), a grooming scale (0–5, higher scores indicate better function) (30, 31), and a paw placement test measuring the proportion of steps taken with the contralateral (uninjured-side) paw (lower scores indicate greater use of the injured forelimb and therefore better recovery) (31). All three tests showed clear severity-dependent deficits on day 2 post-injury, with progressive partial recovery over 6 weeks, greatest in mild and least in severe animals (Figure 2A). To derive a single composite outcome for downstream analyses, we applied principal component analysis (PCA) to the three tests across all post-injury test days in SCI animals, following the syndromic approach previously applied to this model (32, 33). A composite was preferred over reporting each test separately for three reasons. It integrates the three behavioral dimensions into a single statistic that captures overall forelimb function, avoids the multiple-testing burden of treating each test as an independent outcome, and reduces the redundancy among the correlated behavioral measures to a single dominant axis of variation. The first principal component (PC1) explained 65.1% of the total variance and loaded positively on IBB and grooming and negatively on paw placement, confirming that it captures overall forelimb functional status (Figure 2B and Supplemental Figure 2A). Individual PC1 trajectories by severity group and animal are shown in Supplemental Figure 2B. Functional recovery was defined for each animal as the change in PC1 from its nadir, the lowest PC1 score on days 2, 7, or 14, to day 42 (PC1 recovery score). This score is used as the primary prognostic outcome throughout. Because it is a change score, its relationship to the nadir and to the day-42 PC1 score was examined separately (see below).

**Figure 2.**
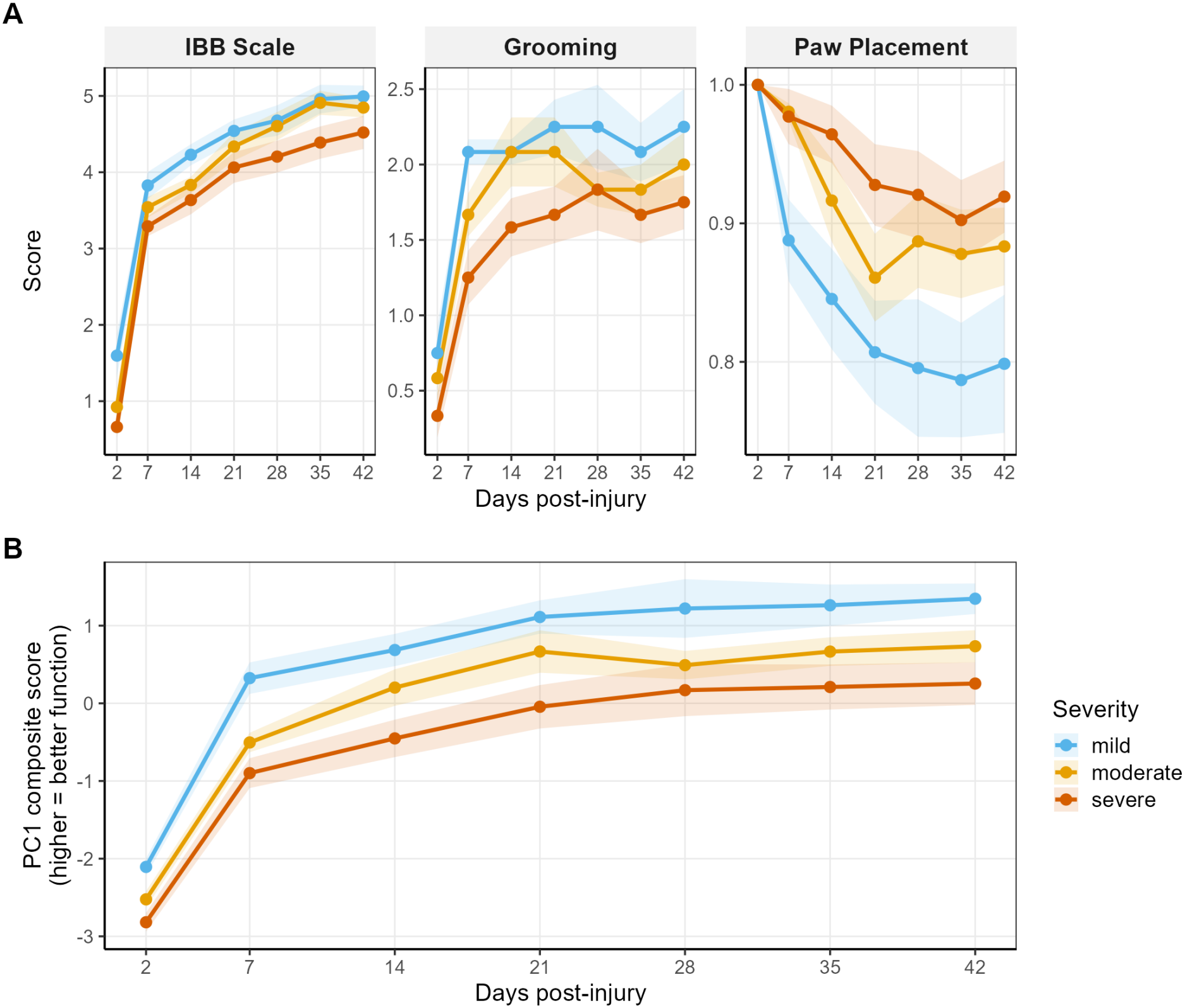
Behavioral trajectories by injury severity. (**A**) Behavioral scores over time for each test (IBB scale, grooming score, paw placement proportion) by severity group (mean ± SEM; *n* = 12 per group). Paw placement shows the proportion of steps taken with the contralateral (uninjured) paw. A lower score reflects greater use of the injured forelimb and thus better recovery. (**B**) Principal component 1 (PC1) composite behavioral score over time by severity group (mean ± SEM; *n* = 12 per group). PC1 explains 65.1% of the variance across the three tests and test days, and higher PC1 indicates better function. Individual animal trajectories are shown in Supplemental Figure 2.

### Peripheral blood differential expression peaks at 48 hours and is driven by severe injury

Differential expression analysis revealed that the 48 hpi time point harbored the dominant transcriptomic signal relative to sham (Figure 3). Severe SCI versus sham at 48 hpi showed the strongest response among the severity groups (89 differentially expressed genes), with most genes expressed at lower levels in SCI than in sham (82 lower, 7 higher). Mild SCI showed fewer differentially expressed genes at 48 hpi (5), and moderate SCI showed limited differential expression at this threshold (2 genes), suggesting a nonlinear relationship between severity and response. Earlier time points (6 and 24 hpi) showed minimal differential expression relative to sham, and comparisons between severity groups yielded few significant genes at any time point (Figure 3B and Supporting Data Values). The dominant acute signal is therefore an injured-versus-uninjured contrast, concentrated at 48 hpi and driven mainly by severe injury, rather than a graded-severity response.

**Figure 3.**
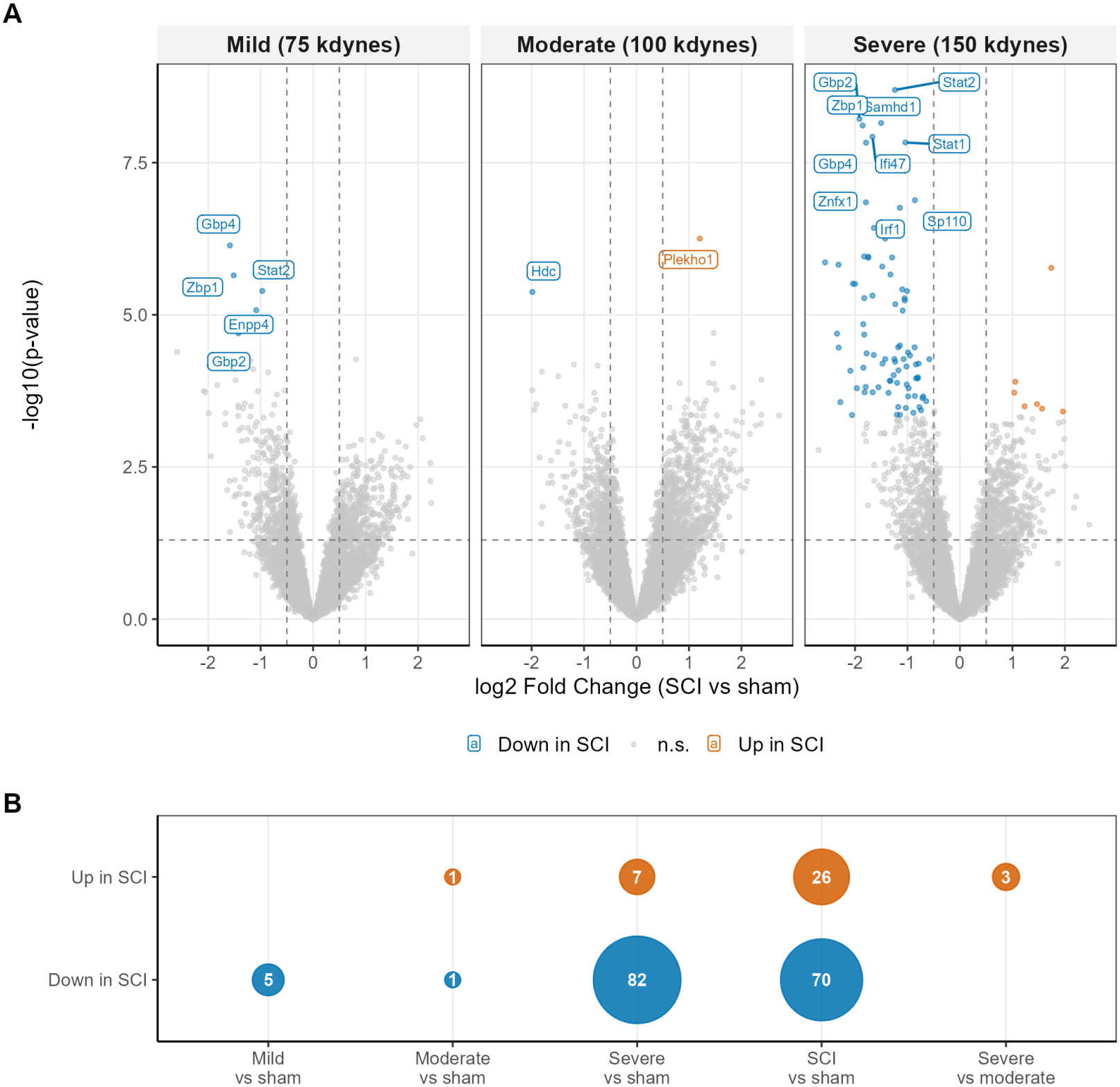
Peripheral blood differential expression is concentrated at 48 hours post-injury. (**A**) Volcano plots of differential gene expression for mild (75 kdyn), moderate (100 kdyn), and severe (150 kdyn) SCI versus sham surgical controls at 48 hpi (limma-voom). Significant genes (FDR < 0.05, |log2 fold change| > 0.5) are highlighted. Negative log2 fold changes indicate lower expression in SCI. Up to 10 significant genes per severity group are labeled, ranked by adjusted *P* value. The horizontal dashed line marks nominal *P* = 0.05, and the vertical dashed lines mark |log2 fold change| = 0.5. (**B**) Number of differentially expressed genes per contrast at 48 hpi (FDR < 0.05, |log2 fold change| > 0.5). Each bubble represents one contrast and direction (blue, down in SCI; orange, up in SCI). Bubble size and the number inside indicate the gene count. Severe SCI versus sham and pooled SCI versus sham dominate, with most genes lower in SCI, whereas comparisons between severity groups show minimal differential expression. Counts for all contrasts and time points are provided in the Supporting Data Values file.

### A cytotoxic lymphocyte co-expression module tracks injury severity across the acute window

To identify coordinated gene expression programs beyond individual gene changes, we applied WGCNA (34, 35) to the acute transcriptomic data set restricted to SCI animals (6–72 hpi, sham excluded; 114 samples from 36 animals; see Methods). This analysis identified 33 co-expression modules (Supplemental Figure 3). At the animal level, one module was associated with injury severity and one with the PC1 recovery score, and these two modules were taken forward for biological characterization by pathway enrichment analysis.

Expression heatmaps for all 32 genes of the severity-associated module and all 20 genes of the recovery-associated module across the 114 acute SCI samples are shown in Supplemental Figure 4. Pathway enrichment analysis of the 32 genes in the severity-associated module identified significant enrichment in the regulation of natural killer (NK) cell chemotaxis and lymphocyte migration (GO Biological Process; adjusted *P* < 0.05) (36, 37). The MSigDB Hallmark gene set Allograft Rejection, which captures cytotoxic T and NK cell–mediated immune destruction, was the top Hallmark term (adjusted *P* < 0.001), followed by Complement and Interferon Gamma Response (38) (Supplemental Figure 5A). Chemokine and cytokine receptor terms were also enriched in GO Molecular Function and KEGG (Supporting Data Values). These results identify this module as a cytotoxic lymphocyte program. Its top hub genes, granzymes K and A (*Gzmk, Gzma*), perforin-1 (*Prf1*), *Ccl5*, NK cell granule protein 7 (*Nkg7*), and T-bet (*Tbx21*), are core molecular effectors of NK cell and cytotoxic T lymphocyte (CTL) function, consistent with the enrichment profile.

**Figure 4.**
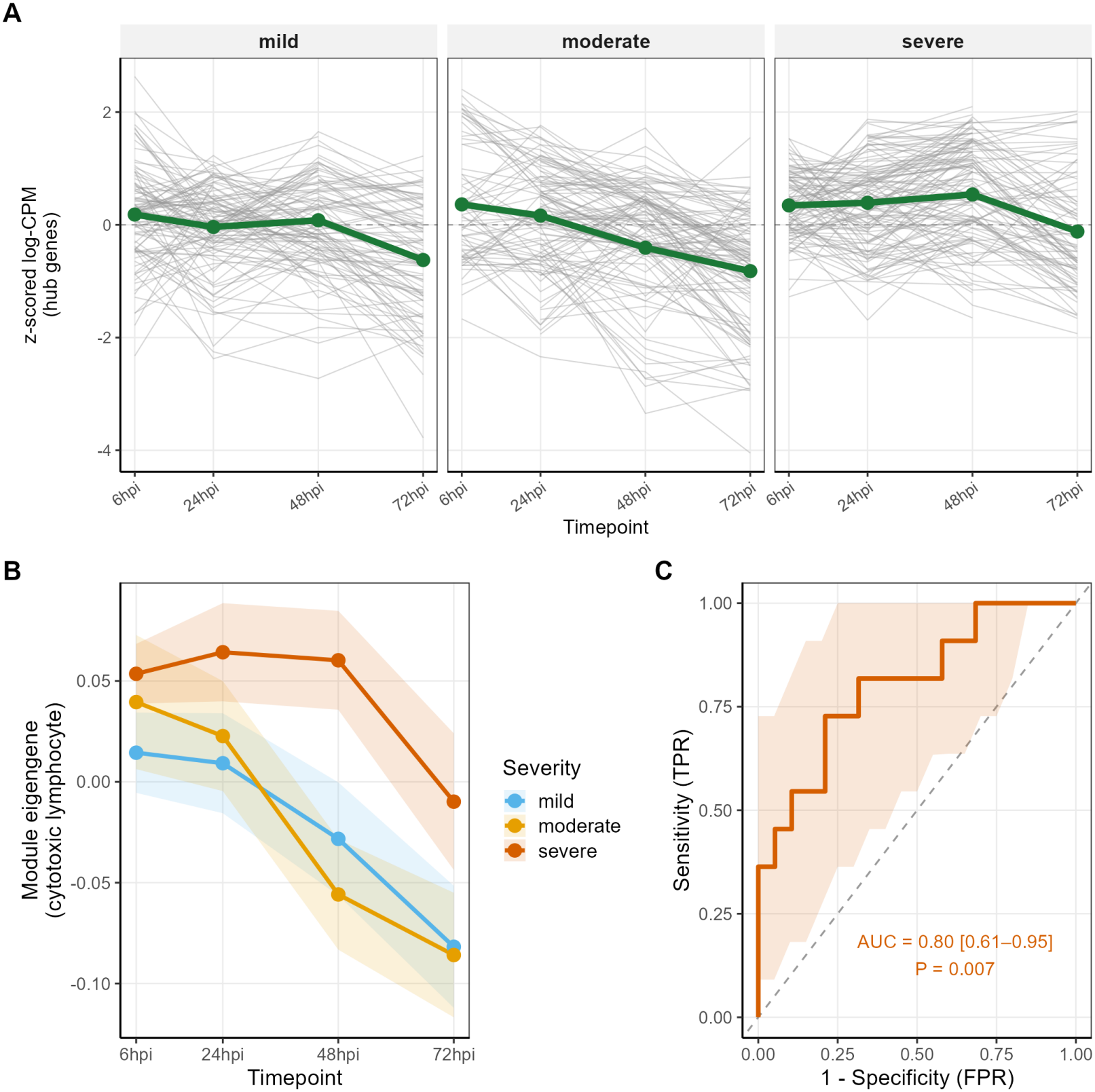
A cytotoxic lymphocyte module tracks injury severity and classifies severe SCI at 48 hours. (**A**) Trajectories of the top 10 hub genes of the cytotoxic lymphocyte module by module membership (kME), as z-scored log-CPM (gray lines, individual animal–gene pairs), faceted by injury severity. The dark green line shows the mean across hub genes and animals in each severity group. Severe SCI maintains elevated expression through 48 hpi, whereas mild and moderate SCI decline. (**B**) Module eigengene by severity group across the acute window (6–72 hpi; mean ± SEM; *n* = 7–11 animals per group and time point). (**C**) Receiver operating characteristic (ROC) curve for discrimination of severe from non-severe SCI by the module eigengene at 48 hpi (*n* = 30, 11 severe). AUC = 0.80 (95% bootstrap CI, 0.61–0.95), Mann-Whitney *P* = 0.007. The shaded band shows the bootstrap CI on sensitivity, and the dashed diagonal indicates chance performance.

**Figure 5.**
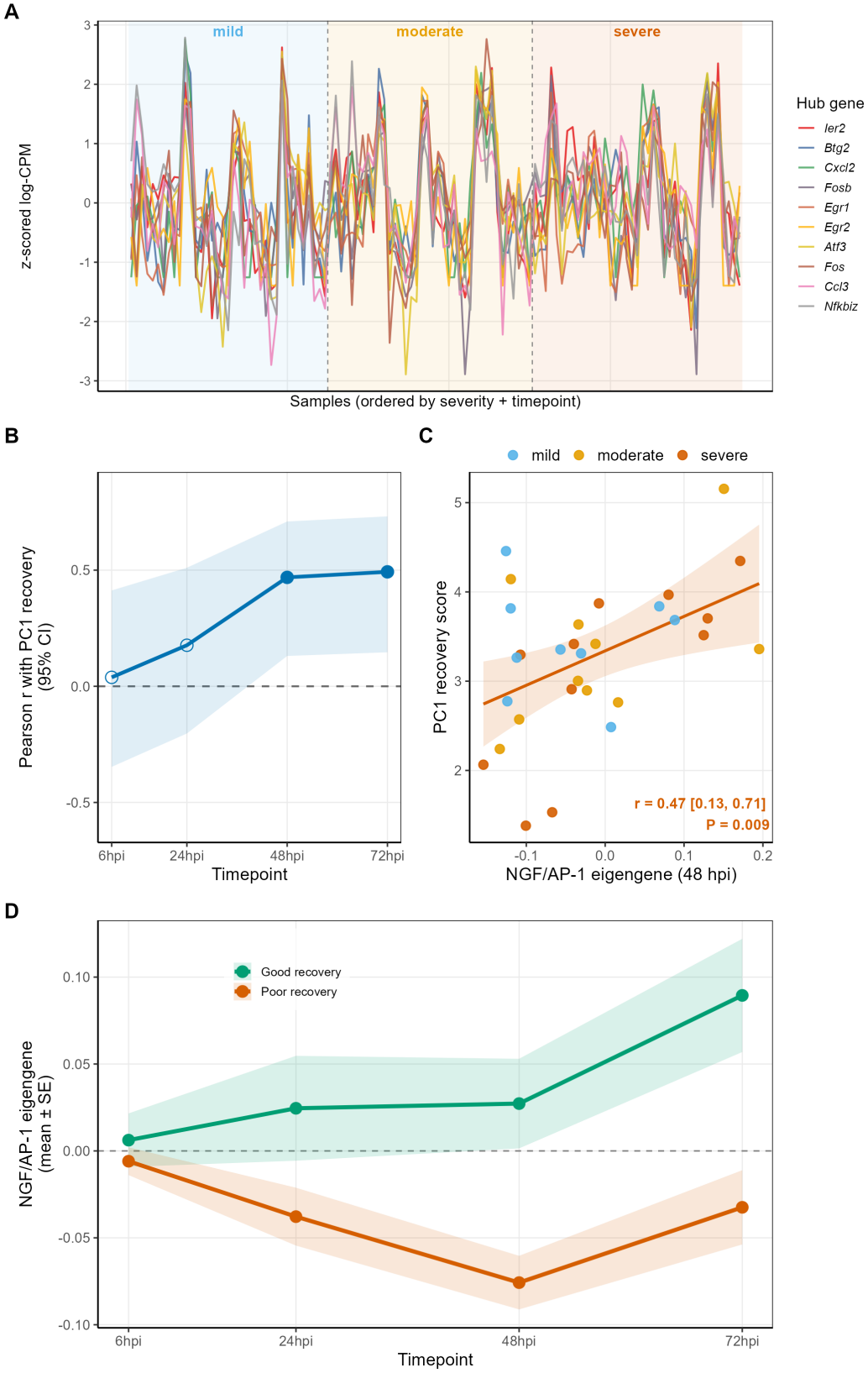
An NGF/AP-1 neuro-immune module shows phase-specific emergence of prognostic information. (**A**) Expression of the top 10 hub genes of the NGF/AP-1 module by kME (z-scored log-CPM) across the 114 acute SCI samples, ordered by severity and time point. Pathway enrichment identified this module as enriched for NGF-stimulated transcription, signaling by NTRK1 (TRKA), TNF-α signaling via NF-κB, and IL-17 signaling (Supplemental Figure 5). (**B**) Pearson *r* between the module eigengene and the PC1 recovery score at each acute time point, with 95% CI shading (linear regression across all animals; *n* = 27–30 animals per time point). Filled markers indicate *P* < 0.05. The prognostic signal emerges in the subacute phase (48–72 hpi). (**C**) PC1 recovery score against the module eigengene at 48 hpi (*r* = 0.47; 95% CI, 0.13–0.71; *P* = 0.009; *n* = 30 animals). Each point represents one animal, colored by injury severity, and the line shows the linear fit with 95% confidence band. (**D**) Module eigengene across the acute window in animals with good and poor recovery (median split of the PC1 recovery score; mean ± SEM). The two groups are nearly indistinguishable at 6 hpi, when the eigengene is uniform across animals, and diverge through 24 and 48 hpi, with the largest separation at 72 hpi.

The co-expression and severity-dependent dynamics of the top hub genes defining this module are shown in Figure 4A. Module eigengene trajectories across the four acute time points revealed a separation of severe from milder injuries. Severe SCI animals maintained elevated cytotoxic lymphocyte module expression through 48 hpi, whereas expression in mild and moderate SCI animals declined from 24 to 72 hpi (Figure 4B). At the animal level, the module eigengene differed across severity groups (one-way ANOVA, *F*(2, 35) = 4.34, *P* = 0.021; *n* = 36), with higher values in severe than in moderate SCI (Tukey *P* = 0.024) and a smaller difference relative to mild SCI (*P* = 0.075), but it was not correlated with the PC1 recovery score (*r* = –0.25, *P* = 0.13).

To evaluate the diagnostic utility of this module, we tested how well the eigengene separated severe from non-severe SCI at each time point. Because the module eigengene is a single predictor, it was evaluated directly using its AUC with bootstrap confidence intervals and via logistic regression. Discrimination was strongest at 48 hpi, with an AUC of 0.80 (95% CI, 0.61–0.95; Mann-Whitney *P* = 0.007) and an odds ratio of 4.6 per standard deviation of the eigengene (95% CI, 1.4–14.8; *P* = 0.011; Figure 4C and Supplemental Figure 6A). At the 0.5 probability cut-off of the logistic model, accuracy was 73% (95% CI, 56–86%), sensitivity 64% (95% CI, 35–85%), and specificity 79% (95% CI, 57–91%). Discrimination at 6, 24, and 72 hpi was weaker and not significant (AUC 0.69, 0.63, and 0.66, respectively). The decline at 72 hpi coincided with the fall in the eigengene in severe animals between 48 and 72 hpi and with the smaller number of severe animals sampled at this time point (*n* = 28, of whom 8 were severe). Discrimination at 48 hpi was retained under leave-one-out cross-validation (AUC 0.73; 95% CI, 0.50–0.93; Mann-Whitney *P* = 0.039; Supplemental Figure 6B). These data identify the peripheral blood cytotoxic lymphocyte signature at 48 hpi as a candidate diagnostic biomarker for severe cervical SCI.

**Figure 6.**
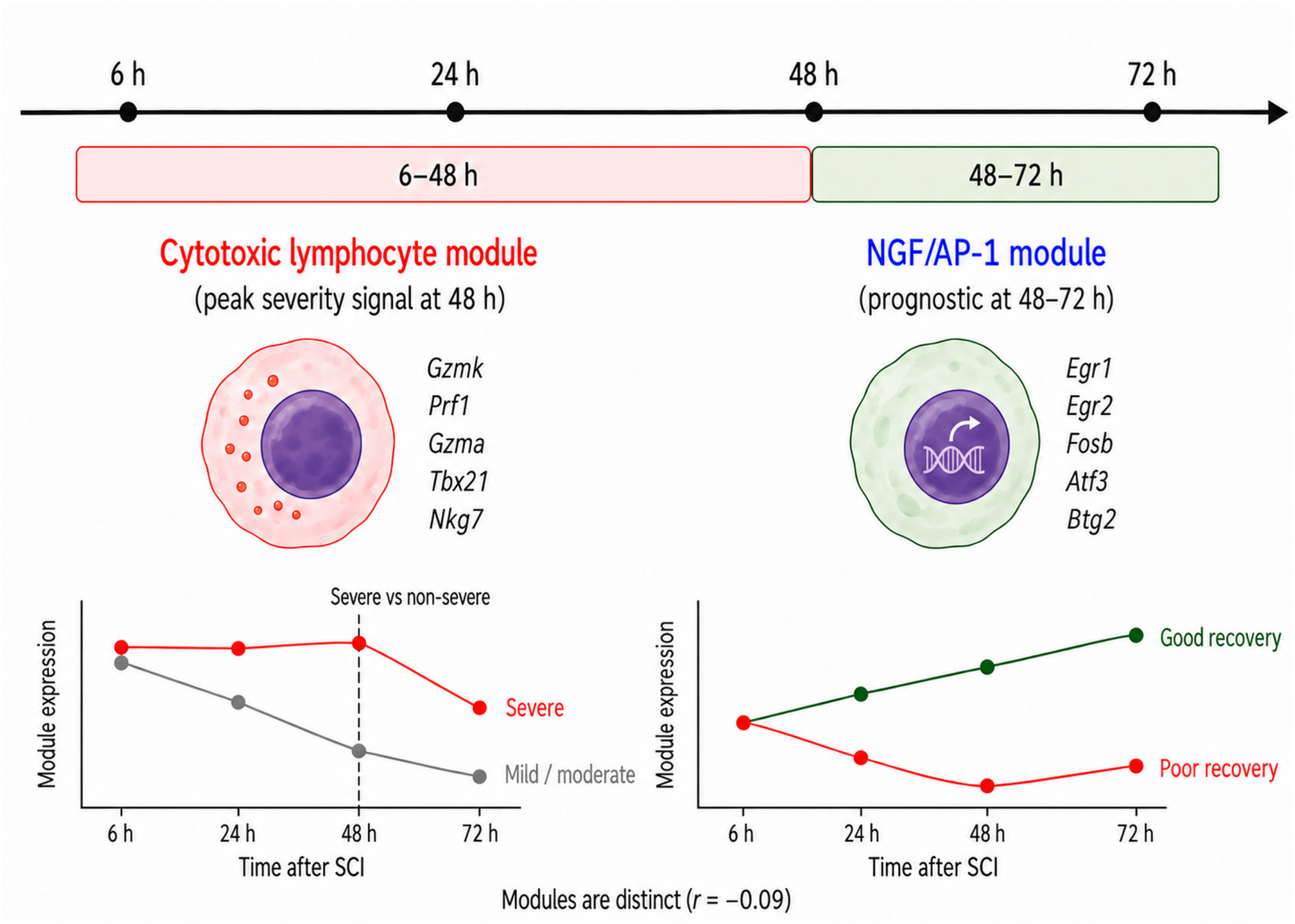
Two distinct blood transcriptomic signatures of severity and prognosis after spinal cord injury. Summary schematic. The cytotoxic lymphocyte module (left; hub genes *Gzmk, Prf1, Gzma, Tbx21*, and *Nkg7*) remains elevated in severe SCI from 6 to 48 hpi, whereas it declines in mild and moderate SCI, so that its eigengene separates severe from non-severe injury at 48 hpi. The NGF/AP-1 module (right; hub genes *Egr1, Egr2, Fosb, Atf3*, and *Btg2*) is uniform across animals at 6 hpi and diverges thereafter, with higher expression at 48–72 hpi in animals that go on to show better 6-week forelimb recovery (good versus poor recovery, median split of the PC1 recovery score; schematic representation of Figure 5D). The two module eigengenes are uncorrelated at the animal level (*r* = –0.09), so a single blood draw at 48 hpi can provide both a severity readout and a prognostic readout.

### An NGF/AP-1 neuro-immune module emerges as prognostic in the subacute phase

A second WGCNA module was associated with functional recovery at the animal level (PC1 recovery score, *r* = 0.40, *P* = 0.015; *n* = 36) but did not differ across severity groups (one-way ANOVA, *P* = 0.55). Pathway enrichment analysis of the 20 genes in this module identified a dominant and biologically coherent signal in Reactome. The top enriched pathway was NGF-Stimulated Transcription (5 of 39 pathway genes; adjusted *P* < 0.001), followed by Nuclear Events (Kinase and Transcription Factor Activation) and Signaling by NTRK1 (TRKA) (39). These pathways are represented in the module by the immediate-early transcription factors *Egr1, Egr2, Egr3, Fos*, and *Fosb*, which are canonical transcriptional targets of nerve growth factor (NGF)/TrkA signaling and act through activator protein-1 (AP-1) and related factors (Figure 5A and Supplemental Figure 4B). Additional enrichments included TNF-α Signaling via NF-κB (MSigDB Hallmark; 12 of 20 module genes) and IL-17 signaling and C-type lectin receptor signaling (KEGG) (Supplemental Figure 5B), as well as sequence-specific DNA binding (GO Molecular Function), regulation of the inflammatory response (GO Biological Process), and the WikiPathways Spinal Cord Injury pathway (Supporting Data Values). Collectively, the enrichment profile identifies a neuro-immune module positioned at the intersection of NGF/AP-1–mediated transcription, inflammatory stress signaling, and cytokine response. Its top hub genes, *Ier2, Btg2, Cxcl2, Fosb, Egr1, Egr2, Atf3, Fos, Ccl3*, and *Nfkbiz*, combine canonical immediate-early effectors of NGF/TrkA and AP-1 signaling with NF-κB–responsive inflammatory genes.

To assess prognostic utility at each acute time point, we regressed the PC1 recovery score on the module eigengene by linear regression across all animals (see Methods). This analysis revealed a phase-specific emergence of the prognostic signal (Figure 5B). At 6 hpi the eigengene showed little variance across animals, with values clustered tightly around zero regardless of subsequent recovery, and it was not associated with outcome (*r* = 0.04, *P* = 0.85). At 24 hpi the association remained absent (*r* = 0.18, *P* = 0.36). At 48 hpi the module was prognostic (*r* = 0.47; 95% CI, 0.13–0.71; *P* = 0.009), and the 72 hpi time point showed the same pattern (*r* = 0.49; 95% CI, 0.15–0.73; *P* = 0.008). Individual animals at 48 hpi are shown in Figure 5C. The prognostic signal of the module therefore emerges in the subacute phase (48–72 hpi) and is not detectable during the early phase (6–24 hpi). The association was also retained under leave-one-out cross-validation at both 48 hpi (*r* = 0.34; 95% CI, 0.01–0.63; permutation *P* = 0.010) and 72 hpi (*r* = 0.37; 95% CI, 0.09–0.60; *P* = 0.008; Supplemental Figure 6, C and D). This statistical signal has a clear biological correlate. Animals that later showed better functional recovery at 6 weeks already exhibited higher eigengene expression at 48–72 hpi, whereas animals with poor recovery showed lower expression during the same window. This divergence, minimal at 6 hpi and progressively widening through the subacute phase, is the defining feature of the NGF/AP-1 module as a prognostic blood biomarker (Figure 5D).

Because the PC1 recovery score is the change from each animal’s nadir, a positive association could reflect a deeper early deficit rather than better final function. The eigengene at 48 hpi was not significantly correlated with the nadir (*r* = –0.32, *P* = 0.087), and its correlation with the recovery score (*r* = 0.47) was unchanged after adjustment for the nadir (partial *r* = 0.47, *P* = 0.007) and for the nadir and injury severity together (partial *r* = 0.48, *P* = 0.006; Supplemental Table 1). The eigengene was also associated with the day-42 PC1 score itself once injury severity was taken into account (48 hpi, partial *r* = 0.39, *P* = 0.034; 72 hpi, partial *r* = 0.49, *P* = 0.008). The subacute peripheral blood therefore encodes information about functional outcome 6 weeks later that is not explained by the depth of the initial deficit.

To determine whether this prognostic signal is specific to the acute window, we projected the module eigengene onto independently normalized blood samples collected at 6 weeks post-injury (wpi; *n* = 32 animals). The projected eigengene did not differ between good and poor recovery groups at 6 wpi (Welch’s *t* test *P* = 0.58) and was not correlated with the PC1 recovery score (*r* = 0.03, *P* = 0.86), indicating that the module captures a transient subacute immune state rather than a chronic expression program (Supplemental Figure 7).

The clinical utility of the two modules is functionally segregated. The cytotoxic lymphocyte module is associated with injury severity but not with 6-week functional recovery, whereas the NGF/AP-1 module predicts functional recovery but is not associated with severity. The two module eigengenes were uncorrelated at the animal level (Pearson *r* = –0.09; 95% CI, –0.41 to 0.24; *P* = 0.58; *n* = 36), indicating that they capture distinct dimensions of the acute peripheral blood response. The two modules therefore reflect distinct biological processes, cytotoxic immune mobilization and stress-responsive transcription factor dynamics, that together characterize the acute peripheral blood response to cervical SCI from complementary angles. In this model, both modules showed peak utility in the subacute phase, although the timing of equivalent windows in human SCI will require prospective investigation (Figure 6).

## Discussion

This study asked whether the peripheral blood transcriptome carries phase-specific information about the acute immune response to cervical SCI, and two co-expression modules whose biological identities were established by pathway enrichment analysis indicate that it does. The first module, enriched for NK cell chemotaxis, lymphocyte migration, and the MSigDB Allograft Rejection hallmark, represents the cytotoxic lymphocyte arm of the response. It tracks injury severity across the acute window and discriminates severe from non-severe SCI at 48 hpi. The second module, enriched for the NGF/TrkA–AP-1 transcriptional axis and inflammatory stress response pathways, represents a neuro-immune stress program whose prognostic utility is phase-specific. It varies little across animals at 6 hpi, shows no detectable prognostic signal at 6–24 hpi in this sample, and becomes a recovery-associated signal only in the subacute phase (48–72 hpi), when higher expression predicts better 6-week forelimb recovery. Together, these modules provide nonredundant information from a single blood sample, with the cytotoxic module serving as a diagnostic readout and the NGF/AP-1 module as a prognostic one. They extend our previous TRACK-SCI human study (28) by adding phase-specific resolution and a link to behavioral outcomes that human studies cannot easily provide.

The cytotoxic lymphocyte module represents the transcriptomic signature of NK cell and CTL activation in peripheral blood. Its sustained elevation in severe SCI animals through 48 hpi suggests that severe CNS injury drives prolonged cytotoxic immune activation. This interpretation is consistent with experimental evidence indicating that cytotoxic pathways in lymphocytes influence repair after SCI. T cell–deficient athymic rats show improved locomotor recovery (40), and perforin-deficient mice show improved reinnervation and reduced glial activation after SCI, with greater functional benefit when perforin and adaptive immune deficiencies are combined (41). Cytotoxic lymphocytes can also target oligodendrocytes in CNS inflammatory disease (42). Clonally expanded NK-like CD8+ T cells expressing NKG7, granzyme K, and CCL5 accumulate in the aged spinal cord of humans and mice, where degranulation of granzyme K after injury disrupts myeloid-dependent wound healing. In aged mice, deletion of *Nkg7* promoted wound healing, and depletion of CD8+ T cells improved locomotor recovery (43). *Nkg7, Gzmk*, and *Ccl5* are all hub genes of the cytotoxic module identified here. NK cell and T cell function is impaired after human SCI, with NK cell cytotoxicity lowest after cervical injury and paralleling functional independence scores (23, 44–46), and the SCIentinel prospective multicenter study, the most comprehensive clinical characterization of SCI-IDS, established that immune deficiency depends on injury severity and level, with complete high-level injuries conferring the highest odds of monocyte deactivation and lymphopenia (22). Our data indicate that this process is detectable in peripheral blood at the level of gene co-expression and that severe injury is detectable within the first 48 hours. Human WBC transcriptomic studies have shown that NK cell gene expression is reduced in both chronic and acute SCI relative to uninjured controls (46, 47). Our preclinical data offer a possible reconciliation, in which the initial severity-dependent elevation of the cytotoxic program in the acute window reflects early NK cell mobilization and activation, followed by the progressive suppression documented in human studies. This temporal sequence of acute elevation followed by subacute decline is visible in the module eigengene trajectory and is consistent with the known biology of NK cell exhaustion after sustained activation (48). Several hub genes are also pharmacologically tractable. CCL5 signaling is blocked by the CCR5 antagonist maraviroc, which is approved for HIV infection and promotes recovery after stroke and traumatic brain injury in experimental models (49), and silencing of T-bet (*Tbx21*) limits the differentiation of autoreactive Th1 cells in models of CNS autoimmunity (50).

The phase-specific emergence of the NGF/AP-1 neuroimmune module as a prognostic signal is the most conceptually novel finding of this study. The enrichment profile, dominated by NGF-stimulated, AP-1–mediated transcription alongside TNF-α/NF-κB and IL-17 signaling, positions this module at the intersection of neurotrophic and inflammatory signaling, a combination whose biological consequences may depend on the phase of the immune response in which it is engaged. At 6 hpi the module is nearly invariant across animals, and through 24 hpi it does not predict outcome, suggesting that the initial activation of AP-1–mediated stress transcription is a stereotyped response to SCI that does not differentiate eventual outcome. By 48 hpi the module has differentiated across animals, and those with stronger sustained expression go on to show better functional recovery. A plausible interpretation is that the subacute level of this module reflects the ability to maintain or appropriately reengage immediate-early transcription as the immune response transitions from acute activation toward resolution, a process linked in other contexts to inflammatory resolution, tissue repair, and neurotrophic support. ATF3, a TLR4 transcriptional target and negative feedback regulator of innate immunity (51), has been proposed as a neuroprotective factor in CNS injury. A recent study identified elevated ATF3 protein in blood after experimental SCI, confirmed this elevation within 24 hours of injury in patients from the TRACK-SCI cohort, and showed that *Atf3*-knockout mice have worse neurological outcomes and larger lesions, establishing ATF3 as both a measurable blood biomarker and a neuroprotective molecule (52). Our finding that *Atf3* mRNA is a hub gene of a recovery-predicting WBC coexpression module adds a new dimension to its blood biology, suggesting that it is not only a marker of neuronal injury but also a component of a peripheral immune program whose strength at 48 hpi reports on subsequent functional recovery. EGR2 is required for the late, stable program of alternative macrophage activation and for macrophage plasticity (53, 54), and EGR1 regulates context-dependent vascular and immune responses to injury (55). The AP-1 network is also pharmacologically tractable. The selective c-Fos/AP-1 inhibitor T-5224 is effective in experimental arthritis (56), thereby demonstrating that AP-1 activity can be pharmacologically modulated *in vivo*. In the same cervical contusion model, soluble TNF, a mediator of the TNF-α/NF-κB signaling enriched in this module, has been identified as a therapeutic target (31). The phase-specific behavior of the two modules also has implications for therapeutic timing. An intervention targeting the cytotoxic lymphocyte module would have a relatively broad window of opportunity given its sustained elevation through 48 hpi in severe animals, whereas an intervention designed to enhance or preserve the NGF/AP-1 program would require subacute timing (48–72 hpi) to coincide with the window in which the program is both engaged and prognostically informative. This timing-dependent contrast between diagnostic and prognostic targets is itself a translatable principle for the design of phase-aware immunomodulatory trials in SCI.

Because the two modules are distinct, a single blood sample at 48 hpi, which carries information from both, can interrogate them. In this Long-Evans rat model the subacute window of peak prognostic information falls at 48–72 hpi. We hypothesize that an analogous window exists in human SCI, because the underlying biology of NK cell cytotoxicity, NGF/TrkA signaling, and AP-1–mediated inflammatory resolution is not species-specific. The precise timing of this window in humans is almost certainly different from that in the rat. Comparisons of post-SCI inflammatory kinetics indicate that the cytokine response in humans is extended in time relative to the rat (57, 58), suggesting that the rat 48–72 hpi window of peak prognostic signal may correspond to a later subacute window in humans, whose timing will need to be determined through prospective serial blood sampling in human cohorts. The distinction between the biological concept, phase-specific signatures within the acute immune response, and the species-specific timing of those phases is critical for translational interpretation. Both modules are defined by a small number of biologically coherent hub genes with known functions, making targeted gene expression assays such as NanoString or droplet digital PCR a feasible path to clinical translation. The effect sizes observed, an AUC of 0.80 for severity and a correlation of 0.47 with the PC1 recovery score at 48 hpi, are encouraging for a single-module preclinical approach, and both were retained under leave-one-out cross-validation (AUC 0.73 and *r* = 0.34). Because the modules were identified in this cohort, these estimates require confirmation in independent cohorts.

The translational implications of these findings are grounded in a convergent body of human evidence. The TRACK-SCI study (28) established that, relative to healthy and trauma controls, peripheral blood transcriptomics in acute human SCI identifies coordinated gene expression changes, including shifts in NK and T cell signatures, that distinguish injury severity. The present data extend these findings in a controlled model by showing that a cytotoxic lymphocyte program is severity-dependent and temporally structured and that a separate subacute program is linked to behaviorally quantified functional recovery. Complementary clinical evidence demonstrated that early fluctuations in WBC counts predict long-term neurological recovery and conversion of the American Spinal Injury Association Impairment Scale (AIS) grade in two independent human cohorts (25). Trajectories of routine blood tests, modeled in a large critical care database and validated in the TRACK-SCI cohort, also predict outcome after SCI (59), and peripheral WBC responses have been highlighted as emerging biomarkers for patient stratification and prognosis in acute SCI (24, 60). The present data complement this clinical work by providing a controlled preclinical model with defined severity, quantified outcomes, and a reproducible analytical pipeline. The two modules suggest a clinically actionable framework in which a blood draw at 48 hours after injury, routinely accessible in acute SCI care, could provide both a transcriptomic severity estimate from the cytotoxic module and an early prognostic readout from the NGF/AP-1 module. This two-marker, single–time point concept addresses a major unmet need in acute SCI management, where no blood-based tools exist for real-time severity stratification or outcome prediction. Beyond individual patient management, a validated prognostic blood signature would have direct utility for clinical trial design. Prospective enrichment of trials for patients predicted to show detectable recovery would increase statistical power and reduce the sample sizes required to detect treatment effects, a persistent challenge in SCI intervention trials (61). Validation of these signatures in human acute SCI, beginning with replication in archival samples from TRACK-SCI (26, 27) and similar prospective cohorts, represents an immediate next step.

Several limitations merit acknowledgment. The moderate sample size of 36 SCI animals means that the predictive findings should be considered hypothesis-generating pending replication in larger cohorts. The unilateral cervical contusion model, while highly translatable, does not capture the full spectrum of human SCI mechanisms, including penetrating injuries, vascular injuries, and complete transections. The present analysis focuses on the acute phase, and a companion analysis will characterize how these signatures evolve beyond it. Sex was balanced by design, but formal sex-stratified analyses were not performed. Given emerging evidence for sex differences in SCI immune responses and inflammatory resolution (62–64), this represents an important direction for future work. Finally, while the pharmacological tractability of hub genes is noted, this study does not establish causality between any specific gene program and functional outcome. Mechanistic dissection of the cytotoxic and NGF/AP-1 modules as therapeutic targets requires dedicated experimental work, including timed pharmacological intervention studies in this and related models.

## Methods

### Sex as a biological variable

This study used male and female Long-Evans rats in equal numbers in each experimental group (6 males and 6 females per severity group; 3 males and 3 females in the sham group). Sex was included as a covariate in the differential expression model. The co-expression and predictive analyses did not adjust for sex. The balanced design prevents confounding of group comparisons by sex, but sex-dependent effects were not tested because of the sample size.

### Animals and surgical procedures

Male and female Long-Evans rats aged 70–75 days at the time of surgery were obtained from Simonsen Laboratories (Gilroy, California, USA). Unilateral cervical contusion SCI was induced at C5 with an Infinite Horizon impactor (65) at three injury forces, 75 kdyn (mild), 100 kdyn (moderate), and 150 kdyn (severe), with 12 animals per group, as previously described for this model (31). All animals underwent C5 laminectomy, and the contusion was delivered to the right side of the spinal cord. An additional sham group (laminectomy without contusion; *n* = 6, 3 males and 3 females) was included as a surgical trauma control. Sham animals were sampled only at 6, 24, and 48 hpi and served as the reference group for the differential expression analysis. Sham animals did not undergo behavioral testing beyond confirmation of intact forelimb function and were excluded from the WGCNA and predictive modeling analyses, which were restricted to SCI animals. Blood samples collected from SCI animals at 6 wpi were used only for the projection analysis of the NGF/AP-1 module described below.

### Behavioral testing

Forelimb function was assessed preoperatively, at 2 and 7 days post-injury, and then weekly from day 14 to day 42 post-injury with three tests. These were the IBB forelimb scale (score 0– 9, higher scores indicate better function) (29), a grooming scale (score 0–5, higher scores indicate better function) (30, 31), and a paw placement test (proportion of steps taken with the contralateral paw, with lower scores indicating better recovery of the injured forelimb) (31). The IBB score for each animal and day was the mean of up to four trials. For the composite behavioral score, PCA was applied to the three tests in long format, with one observation per SCI animal and test day (36 animals, 7 test days, 252 observations), using the prcomp function in R, and the loadings were visualized with syndRomics (33). The sign of PC1 was set so that higher scores indicate better function. The day-42 PC1 score, the nadir (the lowest PC1 score on days 2, 7, and 14), and the PC1 recovery score (day-42 score minus nadir) were derived for each animal.

### Blood collection and RNA extraction

Peripheral blood (200 µL) was collected from the lateral tail vein under brief isoflurane anesthesia preoperatively, at 6, 24, 48, and 72 hpi, and at 6 wpi. Blood was immediately added to 10 mL of 1× RBC lysis buffer and incubated at room temperature for 15 minutes to lyse red blood cells. Samples were centrifuged, and the resulting WBC pellet was resuspended in TRIzol reagent. RNA was extracted according to the TRIzol manufacturer’s protocol, and quality was assessed on an Agilent Bioanalyzer. Samples with an RNA integrity number below 7 were excluded.

### Library preparation and sequencing

3*′* tag RNA sequencing libraries were prepared by the UC Davis Genome Center DNA Technologies and Expression Analysis Core with the QuantSeq 3*′* mRNA-Seq Library Prep Kit FWD (Lexogen) from 100 ng of total RNA, quantified with the Qubit RNA HS assay, or from all available RNA for the 18 samples with lower yields. Samples were randomized across three library preparation and sequencing batches and sequenced as single-end reads on an Illumina HiSeq 4000 to a target depth of 10 million reads per sample (median 10.2 million; range, 7.6–20.9 million). Raw reads were processed with HTStream by the UC Davis Bioinformatics Core, which screened out PhiX reads, quantified ribosomal RNA reads, and performed adapter trimming, quality trimming, and length filtering. Reads were aligned to the *Rattus norvegicus* reference genome (Rnor_6.0) with STAR (66), which also generated gene-level counts using Ensembl gene annotation (release 100).

### Quality control and normalization

Raw gene-level counts were analyzed with edgeR (67). Samples with poor library quality or mislabeled duplicates were identified by PCA and sample-to-sample distance analysis and removed (5 samples across all time points). For quality control and network analysis, genes with more than 4 counts per million (CPM) in at least 6 samples were retained across all 198 remaining samples (preoperative, acute, and 6 wpi; 10,335 genes), and libraries were normalized by the trimmed mean of M values (TMM) method (68). For differential expression, the 132 acute samples (6–72 hpi) from 42 animals (36 SCI, 6 sham) were filtered and normalized separately using the same criteria, resulting in 9,764 genes. Log-CPM values were computed with a prior count of 0.5.

### Differential expression analysis

Differential expression was performed with limma-voom (69, 70) using a cell-means model with one coefficient per combination of injury group and time point, together with sex and RNA extraction batch (entered as a numeric covariate), applied to all acute samples, including sham. Within-animal correlation across repeated time points was estimated with duplicateCorrelation (71) and incorporated into the linear model fit. Contrasts were defined between each SCI severity and sham at the time points at which sham samples were available (6, 24, and 48 hpi), between all SCI animals pooled and sham at the same time points, and between severity groups at all acute time points. Positive log2 fold changes indicate higher expression in SCI. Differentially expressed genes were defined by a false discovery rate (FDR) below 0.05 (Benjamini-Hochberg) (72) and an absolute log2 fold change above 0.5.

### WGCNA

WGCNA was performed with the WGCNA R package (35). The network input was the log-CPM matrix from the full quality-control normalization (10,335 genes), restricted to the 114 acute samples from the 36 SCI animals (6–72 hpi; sham excluded). A signed hybrid network was constructed with soft-thresholding power of 4, which yielded the best fit to the scale-free topology (R^2^ = 0.91) and a mean connectivity of 61 (Supplemental Figure 3). Power 3 also exceeded the *R*^2^ threshold of 0.85 (*R*^2^ = 0.89) but gave a higher mean connectivity of 122. The network was built blockwise with the default maximum block size of 5,000 genes (three blocks), a minimum module size of 7 genes, a module reassignment threshold of 1 × 10^–6^, and a merge height of 0.25 (modules with eigengene correlation above 0.75 were merged). This yielded 33 modules plus unassigned genes (grey module). Module eigengenes were averaged across time points for each animal (*n* = 36) and related to injury severity (coded 1 to 3) and to the PC1 recovery score by Pearson correlation to identify the modules taken forward. For these modules, severity was also tested as a categorical factor by one-way ANOVA with Tukey post hoc tests. Uncorrected *P* values are reported as hypothesis-generating given the sample size. Hub genes were defined as the genes with the highest module membership (kME) within each module of interest.

### Pathway enrichment analysis

Pathway enrichment analysis was performed with the enrichR R package (36, 37). All genes in each module of interest (cytotoxic lymphocyte module, 32 genes; NGF/AP-1 module, 20 genes) were converted to human gene symbols by capitalization, which applies to the conserved genes in these modules. Enrichment was queried against GO Biological Process 2023, GO Molecular Function 2023 (73), KEGG 2021 Human (74), Reactome 2022 (39), WikiPathways 2023 Human (75), and MSigDB Hallmark 2020 (38), using the default Enrichr background. Significant terms were defined by a Benjamini-Hochberg–adjusted *P* below 0.05. Module biological identity was assigned based on the enrichment profile rather than on hub gene inference alone.

### Projection of the NGF/AP-1 module onto 6-week samples

The 6 wpi samples from SCI animals were filtered (more than 4 CPM in at least 3 samples) and TMM-normalized individually. The NGF/AP-1 module genes expressed in both the acute and 6 wpi data (15 of 20 genes) were standardized, and the 6 wpi samples were projected onto the first principal axis of these genes as defined in the acute SCI samples. The sign of the projection was set to correlate positively with the network eigengene in the acute samples (*r* = 0.99). The projected eigengene was compared between animals with good and poor recovery (median split of the PC1 recovery score) by Welch’s *t* test and correlated with the PC1 recovery score.

### Severity classification

Classification of severe versus non-severe SCI used the cytotoxic lymphocyte module eigengene as a single predictor at each acute time point. Discrimination was quantified by the AUC of the eigengene, computed with the pROC R package (76) with the direction fixed so that higher eigengene values indicate severe injury. Confidence intervals for the AUC were derived from 10,000 bootstrap resamples of the animals, and the difference in eigengene between severe and non-severe animals was tested by the Mann-Whitney *U* test, which is equivalent to testing whether the AUC differs from 0.5. Logistic regression of severity on the standardized eigengene provided the odds ratio per standard deviation. Accuracy, sensitivity, and specificity are reported at a predicted probability of 0.5, with Wilson 95% confidence intervals. As a more conservative check, the logistic model was also evaluated by leave-one-out cross-validation, in which the model was refitted without each animal and used to predict that animal. The cross-validated AUC was computed from these out-of-sample predicted probabilities, with a bootstrap confidence interval and a Mann-Whitney *P* value.

### Prognostic modeling

The PC1 recovery score was regressed on the NGF/AP-1 module eigengene at each acute time point by ordinary least squares across all animals. PC1 was used as the sole behavioral outcome (see Results). For each time point we report the Pearson *r* with its 95% confidence interval and the *P* value of the slope. Adding a quadratic eigengene term did not improve the fit at any time point, supporting a linear model. The regression was also evaluated by leave-one-out cross-validation. The PC1 recovery score of each animal was predicted from a model fitted to the remaining animals, and the Pearson correlation between predicted and observed scores was computed, with a bootstrap 95% confidence interval and a one-sided permutation *P* value from 10,000 permutations of the outcome, in which the full cross-validation was repeated. Module eigengenes were computed from all animals before cross-validation. To assess whether the association with the PC1 recovery score depended on the nadir, the eigengene was also correlated with the recovery score after adjustment for the nadir, and for the nadir and injury severity, and with the day-42 PC1 score after adjustment for severity (partial Pearson correlation, two-sided permutation *P* values from 10,000 permutations).

### Statistics

All analyses were performed in R version 4.6.0 (77) using edgeR 4.10.0, limma 3.67.3, WGCNA 1.74, enrichR 3.4, pROC 1.19.1, syndRomics 0.1.0, and ggplot2 4.0.3. Tests were two-sided unless stated otherwise. Correlations are Pearson correlations. Multiple testing correction was performed using the Benjamini-Hochberg method for differential expression and enrichment analyses. *P* values below 0.05 were considered significant. Group data are presented as mean ± SEM unless stated otherwise in the figure legends.

### Study approval

All animal procedures were approved by the Institutional Animal Care and Use Committee of the University of California, San Francisco (protocol AN125043) and were performed in accordance with the NIH *Guide for the Care and Use of Laboratory Animals*.

### Data availability

RNA-seq count data, sample metadata, and behavioral outcomes have been deposited in the Open Data Commons for Spinal Cord Injury (ODC-SCI). The dataset DOI will be provided upon acceptance, before publication. The analysis code, a single R Markdown document that reproduces all analyses and figures from these data, will be made available on GitHub, and the repository link will be provided upon publication. Values for all data points in graphs are reported in the Supporting Data Values file.

## Author contributions

JHG analyzed and interpreted data and revised the draft manuscript. MA curated data. AL, MP, and CO collected data. ATE performed statistical analyses. JRH, MCO, and ARF analyzed data. JCB designed the study and interpreted data. MSB designed the study, interpreted data, and acquired funding. NK designed the study, collected, analyzed, and curated data, acquired funding, and wrote the manuscript. All authors read and approved the final manuscript.

## AI disclosure

Claude Opus 5.5 (Anthropic) was used from October to December 2026 to review, consolidate, and revise the R analysis code and to assist with editing the manuscript text. The authors assume full responsibility for ensuring the integrity and accuracy of AI output presented in this article.

## Acknowledgments

We thank the UC Davis Genome Center DNA Technologies and Expression Analysis Core for library preparation and sequencing, the UC Davis Bioinformatics Core for sequence data processing, the UCSF Center for Advanced Technology for access to the Agilent Bioanalyzer, and the UCSF Laboratory Animal Resource Center for animal care.

## Supplemental material

**Supplemental Figure 1.**
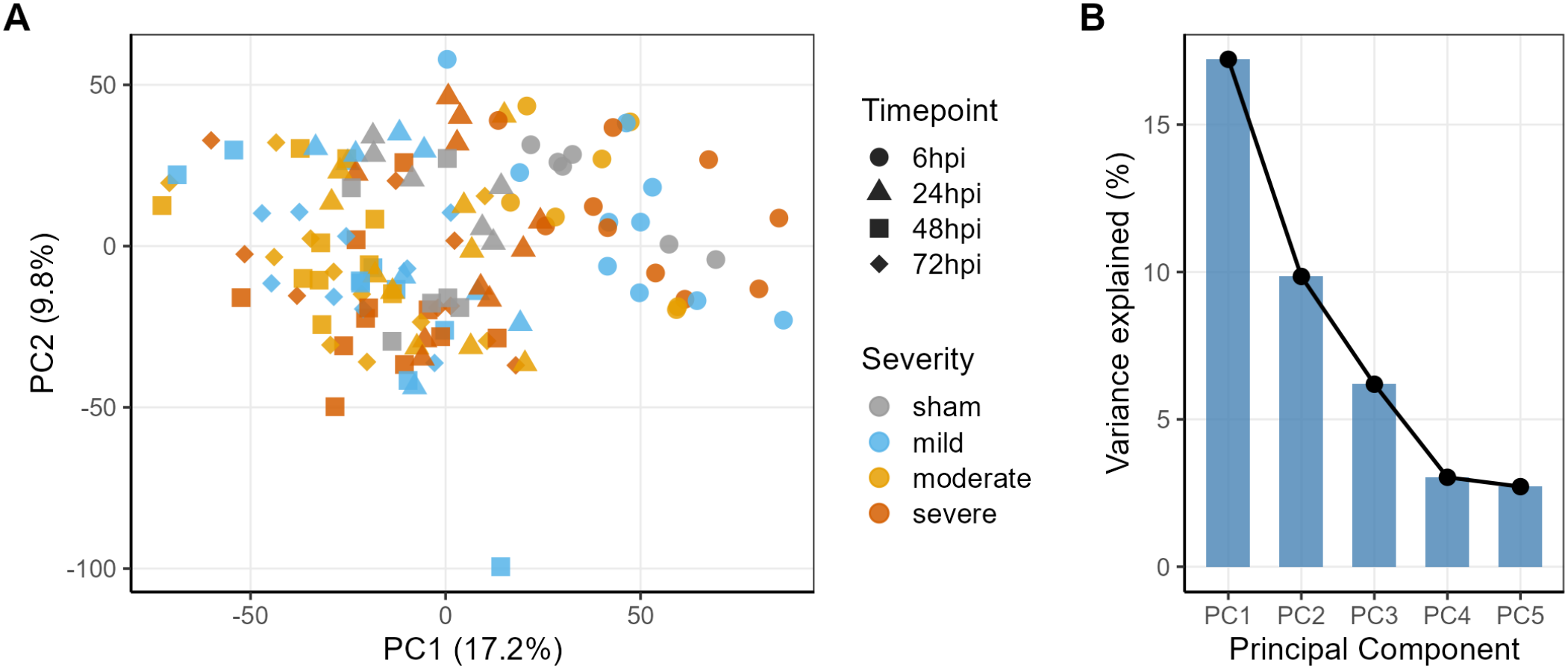
Sample quality control and transcriptomic structure. (**A**) PCA of the 132 acute samples retained after quality control (6–72 hpi; SCI and sham), colored by injury group and shaped by time point. Samples cluster loosely by time point along PC1, with no evidence of systematic batch effects after exclusion of 5 samples during quality control. One 48 hpi sample from a mild SCI animal lies at the extreme of PC2 and was retained. PC1 explains 17.2% and PC2 9.8% of the total variance. (**B**) Scree plot of the variance explained by the top 5 principal components.

**Supplemental Figure 2.**
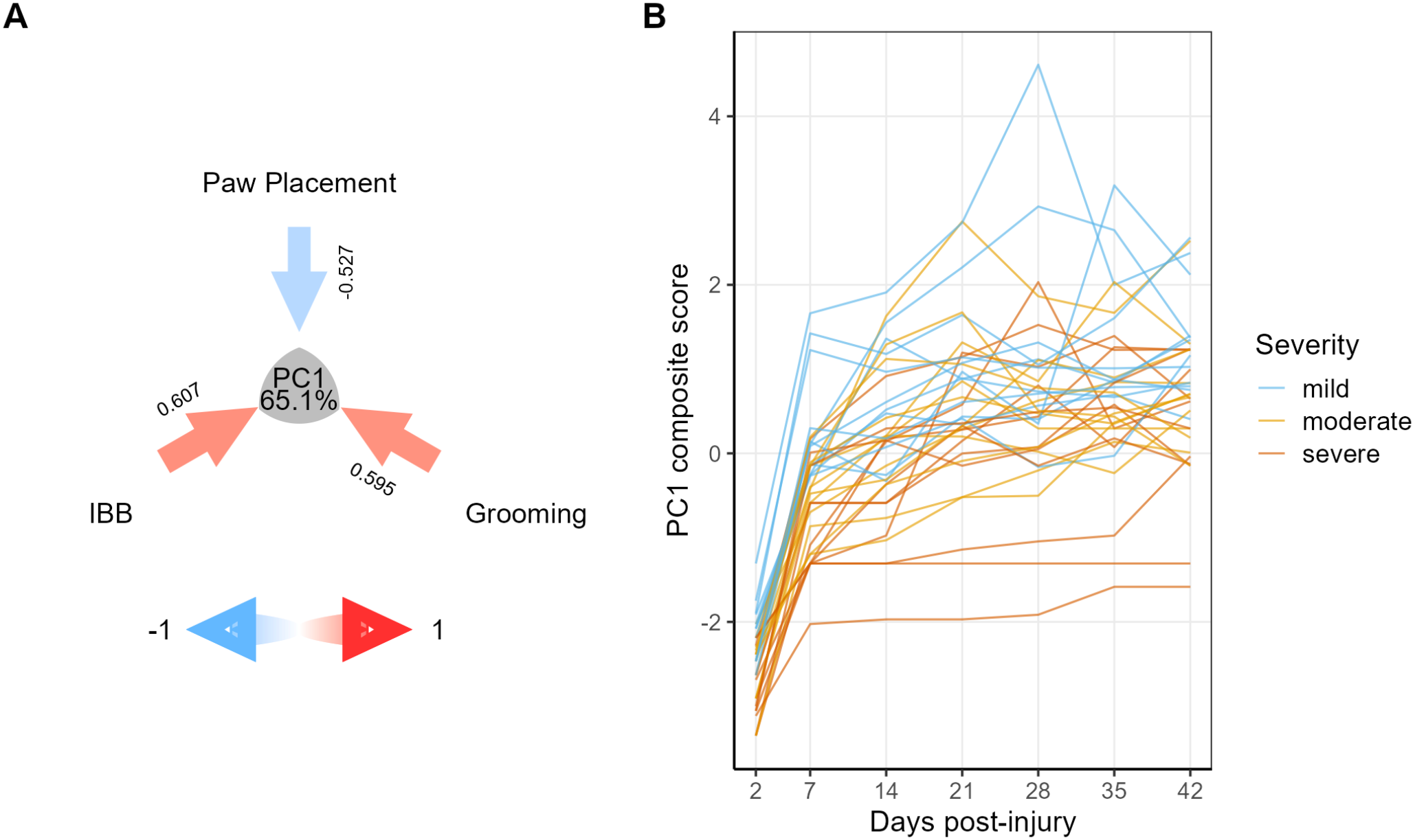
Behavioral composite score construction and individual trajectories. (**A**) syndRomics plot of the PC1 loadings of the three behavioral tests (IBB scale, grooming, paw placement). Arrow color indicates positive (red) or negative (blue) loading on PC1, and arrow size indicates loading magnitude. PC1 explains 65.1% of the variance and represents overall forelimb functional status. (**B**) Individual animal PC1 composite score trajectories from day 2 to day 42 post-injury, colored by injury severity group.

**Supplemental Figure 3.**
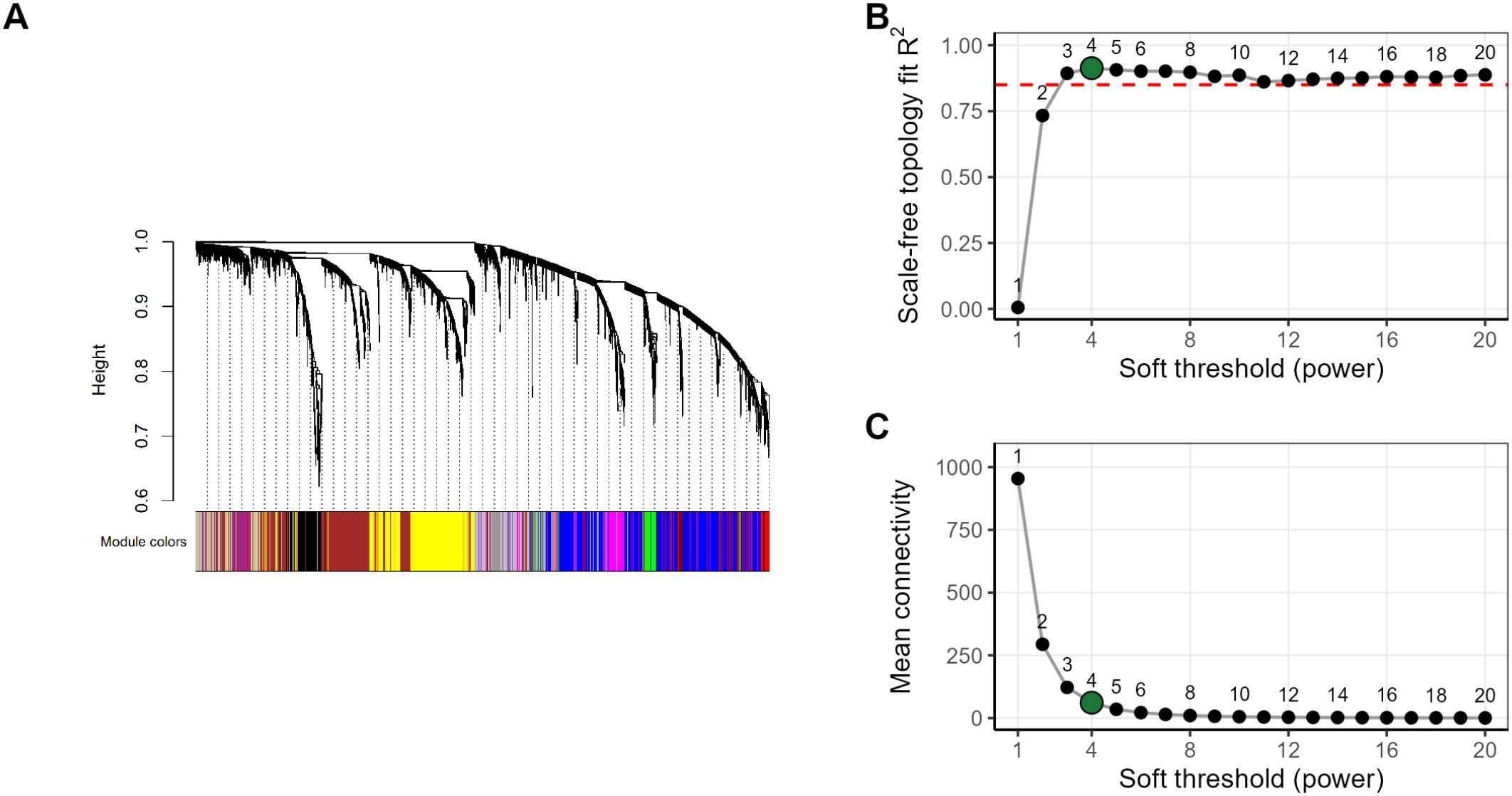
WGCNA network construction. (**A**) Gene dendrogram from hierarchical clustering of the topological overlap dissimilarity for the first of the three network blocks, with module color assignments below. The network comprises 10,335 genes across 114 acute SCI samples and 33 co-expression modules, with unassigned genes in gray. (**B**) Scale-free topology fit (*R*^2^) as a function of soft-thresholding power. The dashed red line indicates *R*^2^ = 0.85. Power 4 (green) gave the highest fit (*R*^2^ = 0.91) with a mean connectivity of 61. Power 3 also exceeded the threshold but gave a higher mean connectivity. (**C**) Mean connectivity as a function of soft-thresholding power.

**Supplemental Figure 4.**
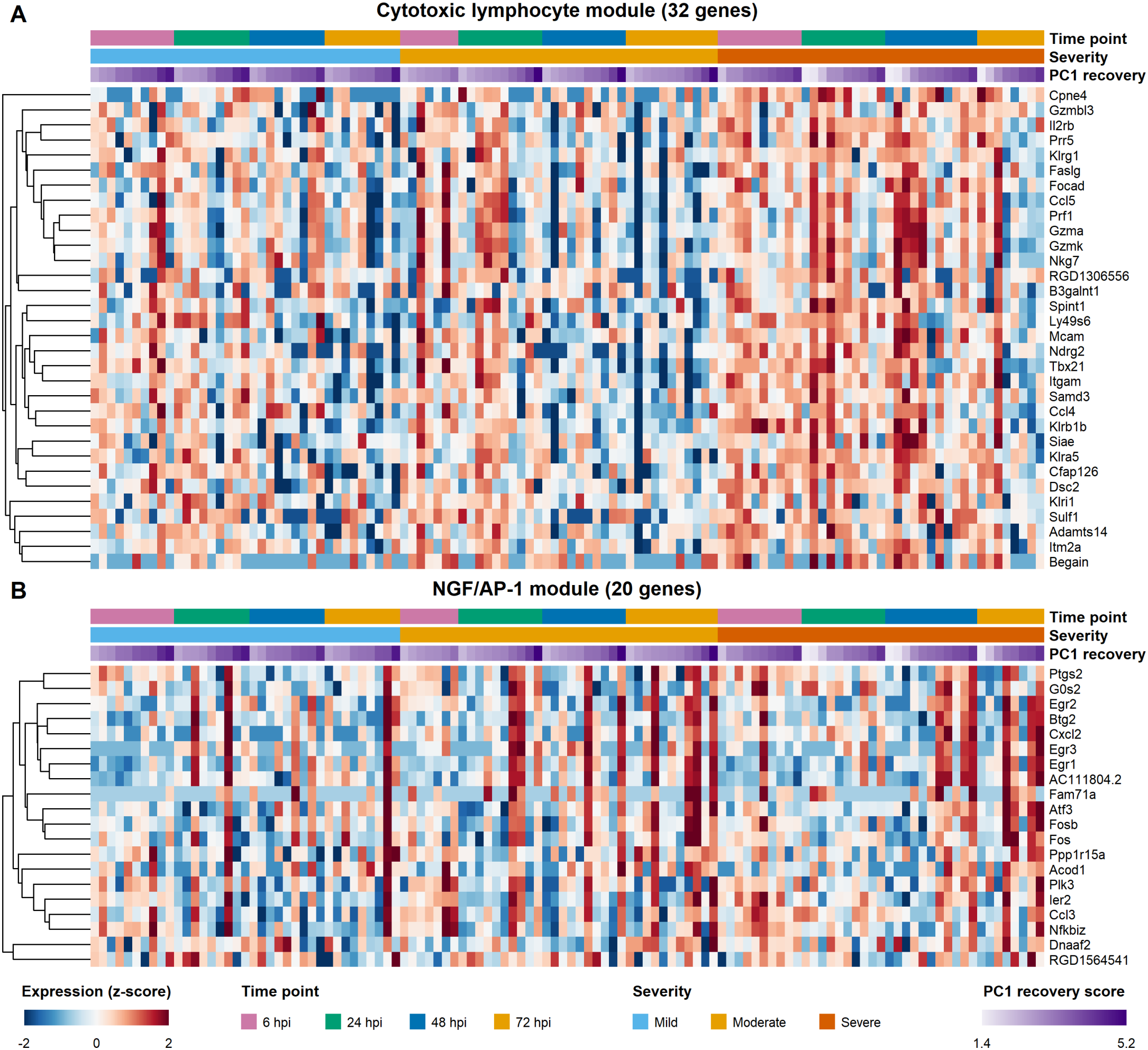
Module gene expression heatmaps across the 114 acute SCI samples. (**A**) Z-scored log-CPM expression of all 32 genes of the cytotoxic lymphocyte module. Samples are ordered by severity, then time point, and then the PC1 recovery score of each animal. Rows are hierarchically clustered, and annotation bars indicate time point, severity group, and PC1 recovery score. (**B**) Z-scored log-CPM expression of all 20 genes of the NGF/AP-1 module across the same samples, with identical sample ordering and annotations. Both panels use the same color scale (z-scores clipped at ±2).

**Supplemental Figure 5.**
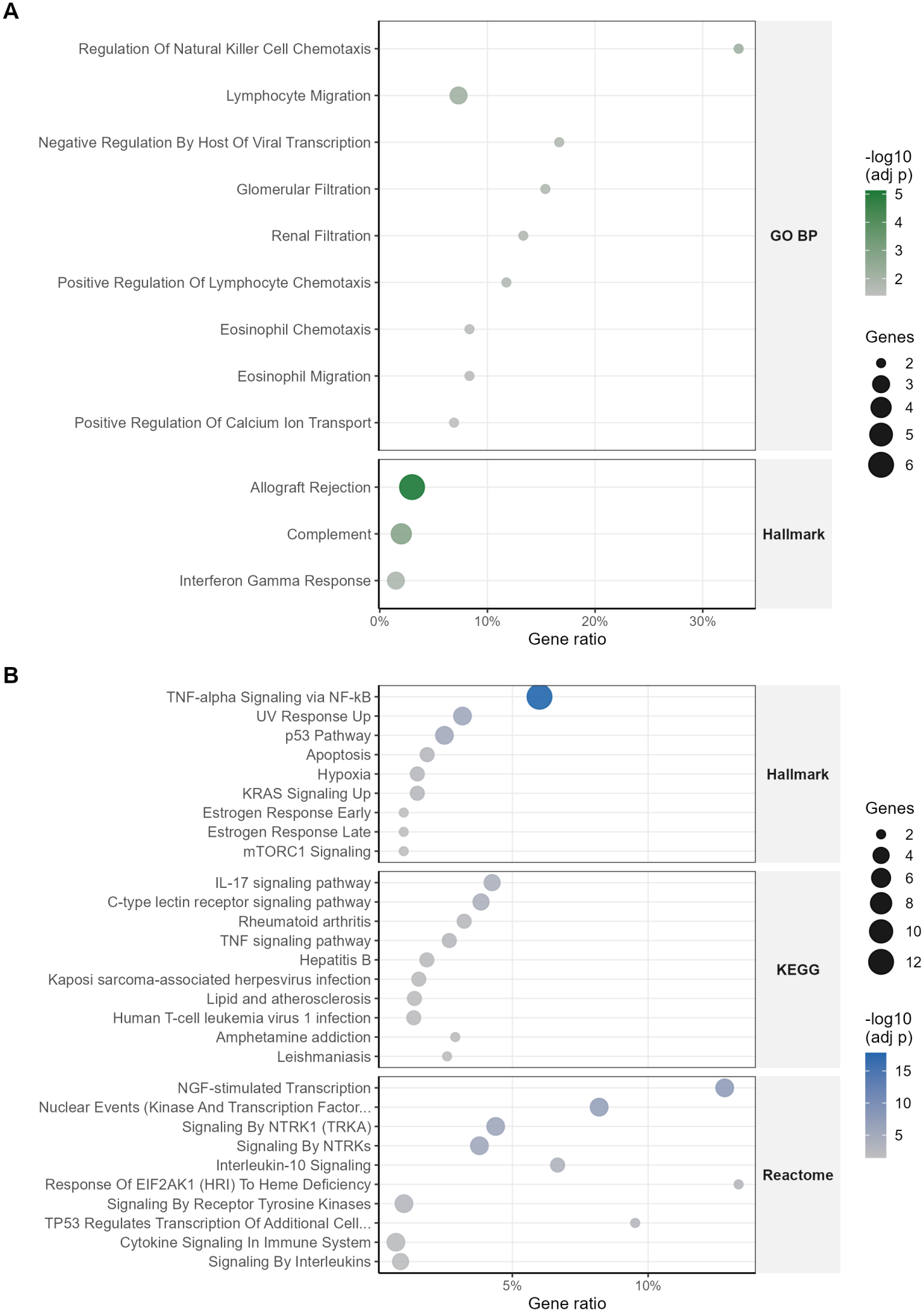
Pathway enrichment analysis of the two co-expression modules. (**A**) Significant enrichment terms (adjusted *P* < 0.05) for the cytotoxic lymphocyte module, by database (GO Biological Process and MSigDB Hallmark). (**B**) Significant terms for the NGF/AP-1 module, by database (Reactome, MSigDB Hallmark, and KEGG). Up to 10 terms per database are shown. Dot size indicates the number of module genes in the term, the x axis the gene ratio (module genes as a fraction of term size), and color intensity –log10(adjusted *P*).

**Supplemental Figure 6.**
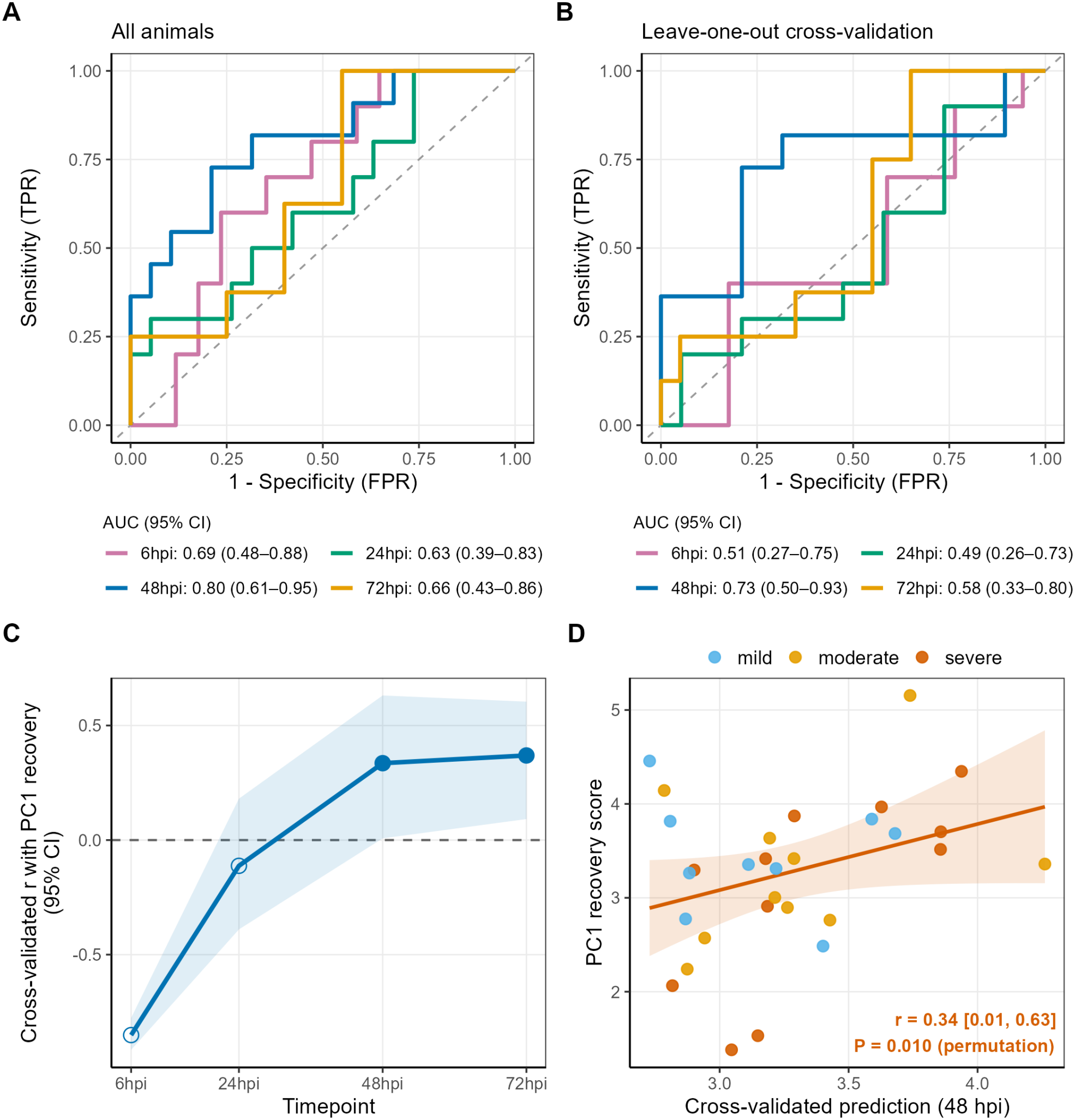
Severity classification and prognostic performance. (**A**) ROC curves for discrimination of severe from non-severe SCI by the cytotoxic lymphocyte module eigengene at 6, 24, 48, and 72 hpi (*n* = 27–30 animals per time point), with AUC values and 95% bootstrap confidence intervals. Discrimination is strongest at 48 hpi (AUC = 0.80, Mann-Whitney *P* = 0.007) and weaker and not significant at the other time points. (**B**) ROC curves of the leave-one-out cross-validated logistic model at each time point. At 48 hpi the cross-validated AUC is 0.73 (Mann-Whitney *P* = 0.039). (**C**) Pearson correlation between leave-one-out predicted and observed PC1 recovery scores from the NGF/AP-1 module eigengene at each acute time point, with 95% bootstrap confidence intervals. Filled markers indicate permutation *P* < 0.05. The strongly negative value at 6 hpi reflects the minimal spread of the eigengene at this time point, leading to downward-biased leave-one-out estimates. (**D**) Leave-one-out predicted versus observed PC1 recovery scores at 48 hpi (*n* = 30), colored by injury severity, with the least-squares line and its 95% confidence band.

**Supplemental Figure 7.**
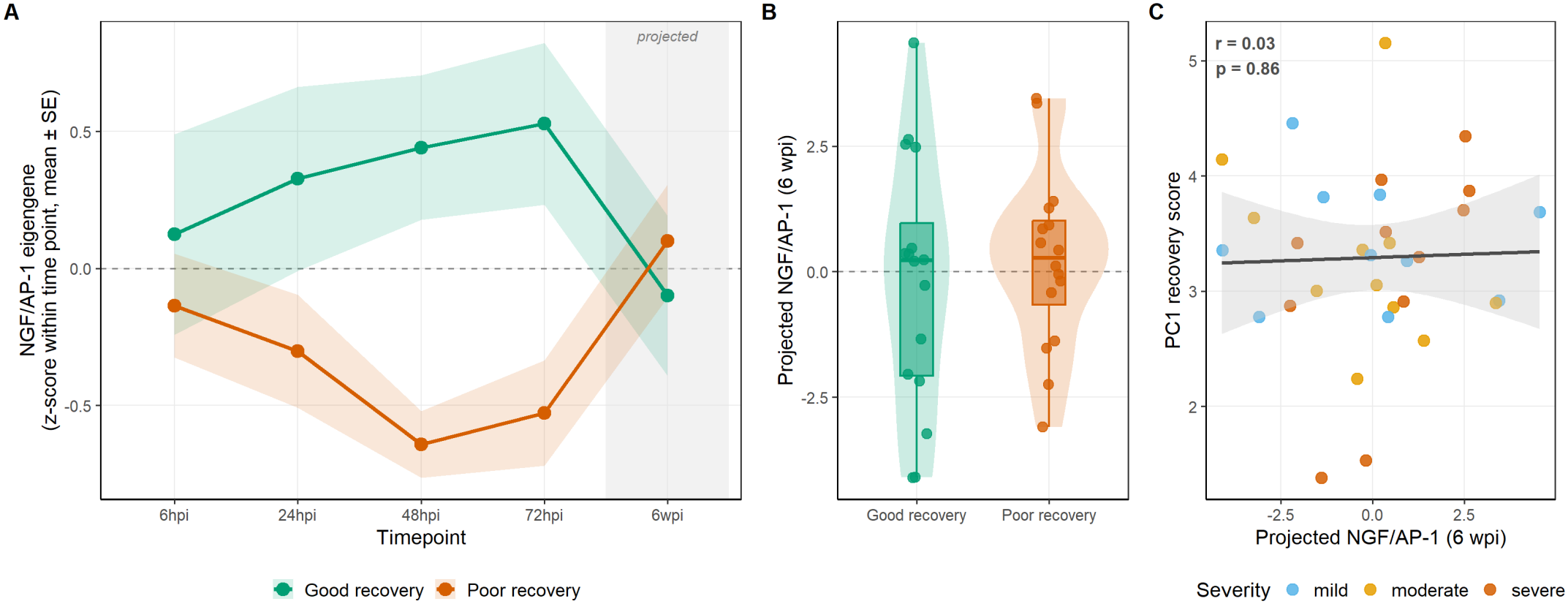
The prognostic signal of the NGF/AP-1 module is specific to the acute window and is not retained at 6 weeks post-injury. (**A**) Module eigengene from the acute window (6–72 hpi) through 6 wpi in animals with good and poor recovery (median split of the PC1 recovery score; mean ± SEM). The 6 wpi value is the eigengene projected onto independently normalized 6 wpi samples (shaded region). Values are z-scored within each time point so that the acute eigengene and the 6 wpi projection are shown on a common scale. (**B**) Projected eigengene at 6 wpi by recovery group (violin plots with box plots showing median and interquartile range, whiskers extending to 1.5 × the interquartile range, and individual animals; Welch’s *t* test *P* = 0.58; *n* = 32 animals). (**C**) Projected eigengene at 6 wpi versus PC1 recovery score (*r* = 0.03, *P* = 0.86; *n* = 32 animals), colored by severity. Together, **B** and **C** show that the prognostic signal of the NGF/AP-1 module is specific to the subacute window (48–72 hpi).

**Supplemental Table 1.** Association of the NGF/AP-1 module eigengene with 6-week outcomes after adjustment for the nadir and injury severity. Pearson and partial Pearson correlations between the module eigengene at 48 and 72 hpi and the PC1 recovery score, the day-42 PC1 score, and the PC1 nadir, with two-sided permutation *P* values (10,000 permutations).

| **Time point** | **Outcome** | **Adjusted for** | ***n*** | ***r*** | ***P*** |
|---|---|---|---|---|---|
| 48 hpi | PC1 recovery score | None | 30 | 0.47 | 0.008 |
| 48 hpi | PC1 recovery score | Nadir | 30 | 0.47 | 0.007 |
| 48 hpi | PC1 recovery score | Nadir + severity | 30 | 0.48 | 0.006 |
| 48 hpi | Day-42 PC1 | None | 30 | 0.25 | 0.20 |
| 48 hpi | Day-42 PC1 | Severity | 30 | 0.39 | 0.034 |
| 48 hpi | PC1 nadir | None | 30 | –0.32 | 0.087 |
| 72 hpi | PC1 recovery score | None | 28 | 0.49 | 0.006 |
| 72 hpi | PC1 recovery score | Nadir | 28 | 0.45 | 0.016 |
| 72 hpi | PC1 recovery score | Nadir + severity | 28 | 0.49 | 0.010 |
| 72 hpi | Day-42 PC1 | None | 28 | 0.40 | 0.024 |
| 72 hpi | Day-42 PC1 | Severity | 28 | 0.49 | 0.008 |
| 72 hpi | PC1 nadir | None | 28 | –0.24 | 0.22 |

Pearson correlation (None) or partial Pearson correlation of the NGF/AP-1 module eigengene with each outcome, with two-sided permutation *P* values (10,000 permutations). The PC1 recovery score is the day-42 PC1 score minus the nadir (the lowest PC1 score among days 2, 7, and 14).

## References

1. Fleming JC, et al. The cellular inflammatory response in human spinal cords after injury. Brain. 2006;129(Pt 12):3249–3269.

2. Ahuja CS, et al. Traumatic spinal cord injury. Nat Rev Dis Primers. 2017;3:17018.

3. Milich LM, et al. Single-cell analysis of the cellular heterogeneity and interactions in the injured mouse spinal cord. J Exp Med. 2021;218(8):e20210040.

4. Hellenbrand DJ, et al. Inflammation after spinal cord injury: a review of the critical timeline of signaling cues and cellular infiltration. J Neuroinflammation. 2021;18(1):284.

5. Hu X, et al. Spinal cord injury: molecular mechanisms and therapeutic interventions. Signal Transduct Target Ther. 2023;8(1):245.

6. Skinnider MA, et al. Single-cell and spatial atlases of spinal cord injury in the Tabulae Paralytica. Nature. 2024;631(8019):150–163.

7. Bracken MB, et al. A randomized, controlled trial of methylprednisolone or naloxone in the treatment of acute spinal-cord injury. Results of the Second National Acute Spinal Cord Injury Study. N Engl J Med. 1990;322(20):1405–1411.

8. Fehlings MG, et al. A Clinical Practice Guideline for the Management of Patients With Acute Spinal Cord Injury: Recommendations on the Use of Methylprednisolone Sodium Succinate. Global Spine J. 2017;7(3 Suppl):203S–211S.

9. Kyritsis N, et al. Acute inflammation initiates the regenerative response in the adult zebrafish brain. Science. 2012;338(6112):1353–1356.

10. Kyritsis N, Kizil C, Brand M. Neuroinflammation and central nervous system regeneration in vertebrates. Trends Cell Biol. 2014;24(2):128–135.

11. Shechter R, et al. Infiltrating blood-derived macrophages are vital cells playing an anti-inflammatory role in recovery from spinal cord injury in mice. PLoS Med. 2009;6(7):e1000113.

12. Stirling DP, et al. Depletion of Ly6G/Gr-1 leukocytes after spinal cord injury in mice alters wound healing and worsens neurological outcome. J Neurosci. 2009;29(3):753–764.

13. Raposo C, et al. CNS repair requires both effector and regulatory T cells with distinct temporal and spatial profiles. J Neurosci. 2014;34(31):10141–10155.

14. Bellver-Landete V, et al. Microglia are an essential component of the neuroprotective scar that forms after spinal cord injury. Nat Commun. 2019;10(1):518.

15. Sas AR, et al. A new neutrophil subset promotes CNS neuron survival and axon regeneration. Nat Immunol. 2020;21(12):1496–1505.

16. Brennan FH, et al. Microglia coordinate cellular interactions during spinal cord repair in mice. Nat Commun. 2022;13(1):4096.

17. Greenhalgh AD, David S, Bennett FC. Immune cell regulation of glia during CNS injury and disease. Nat Rev Neurosci. 2020;21(3):139–152.

18. Bloom O, Herman PE, Spungen AM. Systemic inflammation in traumatic spinal cord injury. Exp Neurol. 2020;325:113143.

19. Brommer B, et al. Spinal cord injury-induced immune deficiency syndrome enhances infection susceptibility dependent on lesion level. Brain. 2016;139(Pt 3):692–707.

20. Ueno M, et al. Silencing spinal interneurons inhibits immune suppressive autonomic reflexes caused by spinal cord injury. Nat Neurosci. 2016;19(6):784–787.

21. Prüss H, et al. Spinal cord injury-induced immunodeficiency is mediated by a sympathetic-neuroendocrine adrenal reflex. Nat Neurosci. 2017;20(11):1549–1559.

22. Kopp MA, et al. The spinal cord injury-induced immune deficiency syndrome: results of the SCIentinel study. Brain. 2023;146(8):3500–3512.

23. Coenen H, Somers V, Fraussen J. Peripheral immune reactions following human traumatic spinal cord injury: the interplay of immune activation and suppression. Front Immunol. 2024;15:1495801.

24. Scheuren PS, et al. Exploring the Landscape of Biomarkers in Spinal Cord Injury. Top Spinal Cord Inj Rehabil. 2025;31(2):1–12.

25. Jogia T, et al. Prognostic value of early leukocyte fluctuations for recovery from traumatic spinal cord injury. Clin Transl Med. 2021;11(1):e272.

26. Tsolinas RE, et al. Transforming Research and Clinical Knowledge in Spinal Cord Injury (TRACK-SCI): an overview of initial enrollment and demographics. Neurosurg Focus. 2020;48(5):E6.

27. Arellano M, et al. Transforming Research and Clinical Knowledge in Spinal Cord Injury (TRACK-SCI): Ten Years of a Prospective Multicenter Acute SCI Cohort. Spinal Cord. In press.

28. Kyritsis N, et al. Diagnostic blood RNA profiles for human acute spinal cord injury. J Exp Med. 2021;218(3):e20201795.

29. Irvine K-A, et al. The Irvine, Beatties, and Bresnahan (IBB) Forelimb Recovery Scale: An Assessment of Reliability and Validity. Front Neurol. 2014;5:116.

30. Bertelli JA, Mira JC. Behavioral evaluating methods in the objective clinical assessment of motor function after experimental brachial plexus reconstruction in the rat. J Neurosci Methods. 1993;46(3):203–208.

31. Huie JR, et al. Machine intelligence identifies soluble TNFa as a therapeutic target for spinal cord injury. Sci Rep. 2021;11(1):3442.

32. Ferguson AR, et al. Derivation of multivariate syndromic outcome metrics for consistent testing across multiple models of cervical spinal cord injury in rats. PLoS One. 2013;8(3):e59712.

33. Torres-Espín A, et al. Reproducible analysis of disease space via principal components using the novel R package syndRomics. Elife. 2021;10:e61812.

34. Zhang B, Horvath S. A general framework for weighted gene co-expression network analysis. Stat Appl Genet Mol Biol. 2005;4:Article17.

35. Langfelder P, Horvath S. WGCNA: an R package for weighted correlation network analysis. BMC Bioinformatics. 2008;9:559.

36. Chen EY, et al. Enrichr: interactive and collaborative HTML5 gene list enrichment analysis tool. BMC Bioinformatics. 2013;14:128.

37. Kuleshov MV, et al. Enrichr: a comprehensive gene set enrichment analysis web server 2016 update. Nucleic Acids Res. 2016;44(W1):W90–W97.

38. Liberzon A, et al. The Molecular Signatures Database (MSigDB) hallmark gene set collection. Cell Syst. 2015;1(6):417–425.

39. Gillespie M, et al. The reactome pathway knowledgebase 2022. Nucleic Acids Res. 2022;50(D1):D687–D692.

40. Potas JR, et al. Augmented locomotor recovery after spinal cord injury in the athymic nude rat. J Neurotrauma. 2006;23(5):660–673.

41. Jakovcevski I, Schachner M. Perforin affects regeneration in a mouse spinal cord injury model. Int J Neurosci. 2022;132(1):1–12.

42. Zaguia F, et al. Cytotoxic NKG2C+ CD4 T cells target oligodendrocytes in multiple sclerosis. J Immunol. 2013;190(6):2510–2518.

43. Kong G, et al. Clonally expanded, targetable, natural killer-like NKG7 T cells seed the aged spinal cord to disrupt myeloid-dependent wound healing. Neuron. 2025;113(5):684–700.e8.

44. Kliesch WF, et al. Restoration of depressed immune function in spinal cord injury patients receiving rehabilitation therapy. Paraplegia. 1996;34(2):82–90.

45. Campagnolo DI, et al. Altered innate immunity following spinal cord injury. Spinal Cord. 2008;46(7):477–481.

46. Herman P, et al. Persons with Chronic Spinal Cord Injury Have Decreased Natural Killer Cell and Increased Toll-Like Receptor/Inflammatory Gene Expression. J Neurotrauma. 2018;35(15):1819–1829.

47. Morrison D, et al. Profiling Immunological Phenotypes in Individuals During the First Year After Traumatic Spinal Cord Injury: A Longitudinal Analysis. J Neurotrauma. 2023;40(23–24):2621–2637.

48. Bi J, Tian Z. NK Cell Exhaustion. Front Immunol. 2017;8:760.

49. Joy MT, et al. CCR5 Is a Therapeutic Target for Recovery after Stroke and Traumatic Brain Injury. Cell. 2019;176(5):1143–1157.e13.

50. Lovett-Racke AE, et al. Silencing T-bet defines a critical role in the differentiation of autoreactive T lymphocytes. Immunity. 2004;21(5):719–731.

51. Gilchrist M, et al. Systems biology approaches identify ATF3 as a negative regulator of Toll-like receptor 4. Nature. 2006;441(7090):173–178.

52. Pan JZ, et al. ATF3 is a neuron-specific biomarker for spinal cord injury and ischaemic stroke. Clin Transl Med. 2024;14(4):e1650.

53. Veremeyko T, et al. Early Growth Response Gene-2 Is Essential for M1 and M2 Macrophage Activation and Plasticity by Modulation of the Transcription Factor CEBPβ. Front Immunol. 2018;9:2515.

54. Daniel B, et al. The transcription factor EGR2 is the molecular linchpin connecting STAT6 activation to the late, stable epigenomic program of alternative macrophage polarization. Genes Dev. 2020;34(21–22):1474–1492.

55. Khachigian LM. Early Growth Response-1, an Integrative Sensor in Cardiovascular and Inflammatory Disease. J Am Heart Assoc. 2021;10(22):e023539.

56. Aikawa Y, et al. Treatment of arthritis with a selective inhibitor of c-Fos/activator protein-1. Nat Biotechnol. 2008;26(7):817–823.

57. Kwon BK, et al. Cerebrospinal fluid inflammatory cytokines and biomarkers of injury severity in acute human spinal cord injury. J Neurotrauma. 2010;27(4):669–682.

58. Stammers AT, Liu J, Kwon BK. Expression of inflammatory cytokines following acute spinal cord injury in a rodent model. J Neurosci Res. 2012;90(4):782–790.

59. Mussavi Rizi M, et al. Modeling trajectories of routine blood tests as dynamic biomarkers for outcome in spinal cord injury. NPJ Digit Med. 2025;8(1):470.

60. Jogia T, et al. Peripheral white blood cell responses as emerging biomarkers for patient stratification and prognosis in acute spinal cord injury. Curr Opin Neurol. 2021;34(6):796–803.

61. Fawcett JW, et al. Guidelines for the conduct of clinical trials for spinal cord injury as developed by the ICCP panel: spontaneous recovery after spinal cord injury and statistical power needed for therapeutic clinical trials. Spinal Cord. 2007;45(3):190–205.

62. Stewart AN, et al. Considerations for Studying Sex as a Biological Variable in Spinal Cord Injury. Front Neurol. 2020;11:802.

63. Reid SK, et al. Sex-dependent effects of peptidylarginine deiminases on neutrophil function and long-term outcomes after spinal cord injury. Exp Neurol. 2025;393:115414.

64. Pacheco MR, et al. Mature neutrophils promote long-term functional recovery after spinal cord injury in a sex-dependent manner [preprint]. 10.1101/2025.02.25.640256. Posted on bioRxiv May 8, 2025.

65. Scheff SW, et al. Experimental modeling of spinal cord injury: characterization of a force-defined injury device. J Neurotrauma. 2003;20(2):179–193.

66. Dobin A, et al. STAR: ultrafast universal RNA-seq aligner. Bioinformatics. 2013;29(1):15–21.

67. Robinson MD, McCarthy DJ, Smyth GK. edgeR: a Bioconductor package for differential expression analysis of digital gene expression data. Bioinformatics. 2010;26(1):139–140.

68. Robinson MD, Oshlack A. A scaling normalization method for differential expression analysis of RNA-seq data. Genome Biol. 2010;11(3):R25.

69. Ritchie ME, et al. limma powers differential expression analyses for RNA-sequencing and microarray studies. Nucleic Acids Res. 2015;43(7):e47.

70. Law CW, et al. voom: Precision weights unlock linear model analysis tools for RNA-seq read counts. Genome Biol. 2014;15(2):R29.

71. Smyth GK, Michaud J, Scott HS. Use of within-array replicate spots for assessing differential expression in microarray experiments. Bioinformatics. 2005;21(9):2067–2075.

72. Benjamini Y, Hochberg Y. Controlling the False Discovery Rate: A Practical and Powerful Approach to Multiple Testing. J R Stat Soc Series B Stat Methodol. 1995;57(1):289–300.

73. Gene Ontology Consortium. The Gene Ontology knowledgebase in 2023. Genetics. 2023;224(1):iyad031.

74. Kanehisa M, Goto S. KEGG: kyoto encyclopedia of genes and genomes. Nucleic Acids Res. 2000;28(1):27–30.

75. Agrawal A, et al. WikiPathways 2024: next generation pathway database. Nucleic Acids Res. 2024;52(D1):D679–D689.

76. Robin X, et al. pROC: an open-source package for R and S+ to analyze and compare ROC curves. BMC Bioinformatics. 2011;12:77.

77. R Core Team. R: A Language and Environment for Statistical Computing. Version 4.6.0. Vienna, Austria: R Foundation for Statistical Computing; 2026. https://www.R-project.org/

